# Inhibitory mechanism for generating hippocampal memory signals in food-caching birds

**DOI:** 10.64898/2026.12.20.775507

**Authors:** Albert J. Wakhloo, Roman Huszár, Selmaan Chettih, Ashok Litwin-Kumar, L.F. Abbott, Dmitriy Aronov

## Abstract

Food-caching birds wield an enormous capacity for remembering individual food caches, but their underlying neural circuitry is unknown. Here, we link this ability in chickadees to the unique connectivity and dynamics of a hippocampal circuit featuring two classes of inhibitory cells, which physiologically resemble mammalian parvalbumin (PV) and somatostatin (SST) neurons. We found that differences between these cells are unremarkable during traditional laboratory navigation behaviors. In contrast, their firing patterns diverge dramatically during transient caching events. This inhibitory change enables an unusual dynamical regime: the hippocampus switches from conventional place coding to uncorrelated, but repeatable patterns unrelated to the place code. We propose a mechanism for this phenomenon: SST-like inhibition stabilizes activity in the rest of the network, while also scrambling it to generate spatially uncorrelated patterns. Our model predicts exceptionally strong recurrent connections between PV-like and excitatory cells, but largely feedforward inhibition from SST-like neurons. We confirm these predictions by measuring synaptic transmission strengths in the hippocampus. The dual-inhibition motif we uncovered enables chickadees to produce neural “barcodes” that uniquely tag individual memories, with SST-like activity acting as a memory switch. This motif is adapted for storing large numbers of memories, could exist in other circuits, and may help explain the diversity of inhibitory cells in the hippocampus.

---

There is a stark contrast between our models of memory and the biological reality of neural circuits. Models usually store memories in the connections of neurons that are physiologically identical and often excitatory^1–4^. Actual memory circuits, however, feature a bewildering diversity of cells – most of it allocated to inhibitory neurons. A single hippocampal subregion can host as many as two dozen types of inhibitory cells^5,6^. What is the role for all this biological complexity?

Hippocampal theories have traditionally ascribed a supporting role to inhibition. Inhibitory cells prevent runaway activity^7,8^, gate inputs into other neurons^9,10^, modify responses of excitatory cells^11,12^, and control the timing of excitatory spikes^11,13,14^. These inhibitory processes are central to hippocampal function. Yet the core computation – the production of a memory pattern – in most theories is the prerogative of connections between excitatory cells^1,3,4^. Whether this assumption is correct is unknown.

We argue that behavior is a major bottleneck in our understanding of cell types. Hippocampal cells are often studied during spatial navigation tasks that do not clearly depend on memory^11,15,16^. In these tasks, the differences between inhibitory cell types are often modest and hard to interpret^17–21^. However, inhibitory neurons are also known to change their firing transiently, during important moments in time^10,22–25^. Memory-related changes of activity could therefore be easy to miss in a navigational behavior that lacks explicit moments of memory storage and recall. As a result, we do not know enough about memory-related activity patterns across cell types to constrain theoretical models. Computational models of inhibitory networks rarely attribute specific memory functions to different subclasses of interneurons^26,27^.

To address these challenges, we study chickadees – specialist birds that use hippocampal memory to find food caches in their environment^28,29^. Each time a chickadee caches food, its hippocampus produces a sparse pattern of population activity (a “barcode”) that is unique to that caching event^30^. Barcodes reactivate during subsequent food retrievals and may be signatures of distinct episodic memories stored by the hippocampus^30,31^. Caches therefore provide an opportunity to study memory-related activity during well-defined moments in time. We first analyze inhibitory firing during caching events, and then develop a theory of how inhibition in a hippocampal circuit can generate memory-related signals.

## Divergent inhibitory activity during caching

Our first goal was to identify the physiological types of I cells in the chickadee hippocampus. We started by applying an array of established metrics to cells in a published dataset^30^. These metrics quantify various features of spike waveforms (e.g. spike width and asymmetry) and firing properties (e.g. rate and regularity)^21,32,33^. Just like in mammals, these features distinguish clusters of excitatory (E) and inhibitory (I) cells (Fig. 1a). We found that most of the features further covaried within the inhibitory cluster. On one end of the cluster, cells had higher rates, more regular inter-spike intervals, and narrower, asymmetric spikes (Fig. 1a,b; Extended Data Figure 1). By these and several other measures, these cells resembled mammalian PV interneurons^21^ (Extended Data Figure 1). Cells at the other end of the inhibitory cluster resembled mammalian SST interneurons. Additional small populations (11.5%) did not cleanly match E and I clusters and may resemble rarer populations of mammalian I cells^21^. We lack information about the actual genetic identities of any cells in chickadees. *A priori*, we also did not know if I cells truly clustered or formed a continuum. Nonetheless, to draw parallels across species, we will refer to the two major physiological patterns as “PV-like” and “SST-like”.

**Figure 1.**
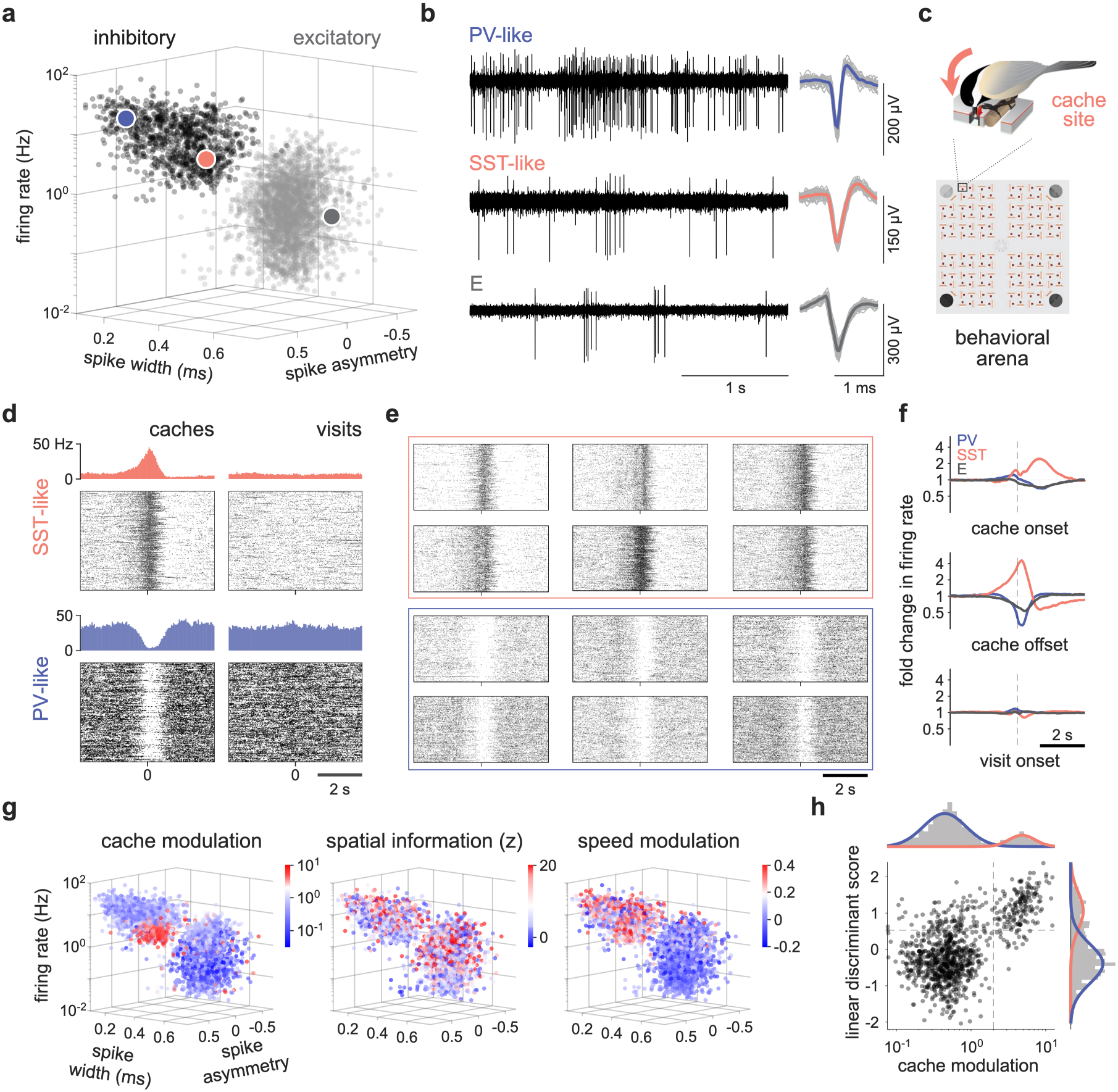
Divergent inhibitory activity during caching. **a**, Physiological features of all recorded neurons. Gray and black are E (n=3773) and I cells (n=1346), respectively. Highlighted points are examples in **b. b**, Filtered voltage traces and waveforms from three neurons (blue: PV-like, salmon: SST-like, gray: E). The waveforms show 50 example spikes and the average. **c**, Schematic of the caching arena with 128 cache sites in a grid and four motorized feeders in the corners^30^. Sites were covered with a rubber flap and had transparent bottoms for visualizing cached seeds with a camera. **d**, Spike rasters and PSTHs of example SST-like and PV-like cells during all caches and visits in a single session, aligned to event offsets. **e**, Rasters of 12 additional simultaneously recorded I cells during caches. **f**, Mean fold change in the firing rate relative to the first 1 s of the window of E, SST-like, and PV-like cells aligned to cache onset, cache offset, and visit onset. **g**, The same scatter as in **a**, but neurons are colored by their cache modulation, z-scored spatial information, and speed modulation. **h**, Scatter and histograms of all the I neurons’ cache modulation scores and projections along a linear discriminant line. Components of Gaussian mixture fits to the histograms are shown in blue and salmon and the separatrices as dashed lines. We used a cross-validated classifier to label cells as cache-enhanced or -suppressed based on physiological features (82% balanced accuracy; recall 94% cache-suppressed, 70% cache-enhanced; precision 94% cache-suppressed, 71% cache-enhanced). A two-component Gaussian mixture fit the discriminant scores better than one Gaussian (likelihood ratio = 96.4, bootstrap p ≤ 0.005; ΔBIC = 75.7).

We analyzed these two inhibitory patterns during behavior. In our experiment, chickadees navigated a square arena with 128 concealed cache sites and four motorized feeders that were only occasionally open^30^ (Fig. 1c). A chickadee mostly hopped between sites, sometimes picking up a sunflower seed from a feeder to eat or cache. It could also retrieve a seed from an existing cache or visually check one of the sites without retrieving seeds. In data pooled from the entire behavioral session, PV- and SST-like cells were unremarkable (Fig. 1d,f). They both showed weak responses to “visits” of perches during which the chickadee did not interact with a cache site. These two classes of cells also had similar tuning to spatial location and to the speed of the animal (Fig. 1g). These results are in line with the mammalian literature: although statistical differences between I cells exist during navigation, these differences are relatively modest^17–21^.

The situation was strikingly different during caching events. Some I cells increased, while others decreased their firing during caching, forming a bimodal distribution of responses across the population (Fig. 1d-h). Responses diverged throughout the entire caching event, starting at the onset, but were strongest at the offset of the cache – averaging a 4.6-fold increase and a 3.4-fold decrease in firing rate from baseline. These changes are extreme by the standards of I cells: for example, during spatial navigation typical variations in rate across the environment are ∼10%. Notably, cache responses depended on the physiological type of the neuron. Nearly all cache-suppressed cells were PV-like, while most cache-enhanced cells were SST-like. A linear classifier could predict cache responses from the physiological properties alone (accuracy 94% for cache-suppressed and 70% for cache-enhanced). In fact, physiological properties were bimodal along the dimension that best predicted cache responses, including in held-out cells, suggesting that SST-like and PV-like cells are truly distinct cell types (Fig. 1h). Two of the strongest contributors to this dimension were spike width and spike asymmetry: intrinsic properties likely driven by genetic differences between cells (Extended Data Figure 1).

PV-like and SST-like cells also showed different responses during other interactions with cache sites (retrievals and checks); we will analyze these responses later. In summary, different physiological classes of I cells showed large, transient, and divergent responses during those brief moments in time that are relevant for memory.

## Barcoding by inhibitory circuits

What is the function of our dual-inhibition circuit? We considered a network with three populations (E, PV-like, and SST-like) and asked how it responds across a spatial environment. This question is pertinent because the chickadee hippocampus switches between two very different ways of representing place. During conventional navigation behaviors like hopping through the environment, hippocampal cells show standard spatial tuning (“place code”)^30,32^. In contrast, when birds interact with a site – e.g. to cache food – activity changes in several major ways. First, most E neurons shut down, but the ones that fire do so at exceptionally high firing rates. Second, activity becomes extremely spatially precise. Unlike the place code, which is smooth across the environment, extra cache-related activity (i.e. “barcode”) is uncorrelated even between directly adjacent sites that are only ∼5 cm apart^30^. Third, these barcodes are highly repeatable. Caching and subsequent retrieval at the same site produce much stronger activity correlations than repeated place coding during navigation. Finally, barcodes are unrelated to the place code: e.g. cells often fire during caches that are outside of their place field. We wondered under what conditions a neural network could switch between these two modes of activity.

First, we considered how the three populations might be connected. Our first clue is that E cells are positively correlated with PV-like cells, but anticorrelated with SST-like cells (Fig. 2a). For example, much like the PV-like population, E cells on average suppress their firing during caching. Only a small fraction (<10%) of E cells overcome the suppression and participate in any given caching event^30^. The second clue is that SST-like and PV-like cells differ in their timing relative to E cells (Fig. 2a). We found that across all behaviors, SST-like firing preceded drops in E activity: the lag of their anticorrelation was −85 ms. In contrast, PV-like cells positively correlated to E cells with roughly a zero lag.

**Figure 2.**
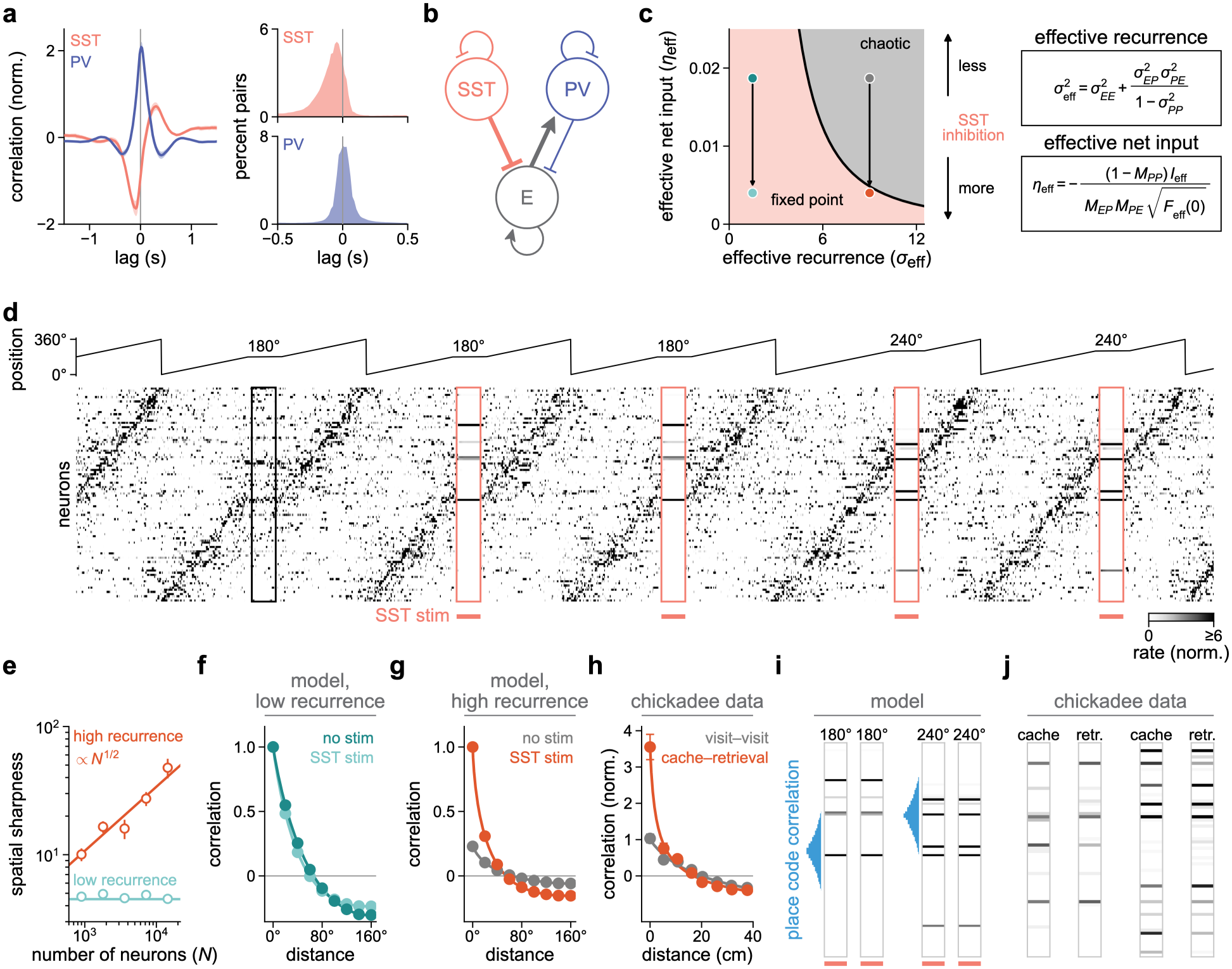
Barcoding by inhibitory circuits. **a**, Cross-correlation between E cells and both SST-like and PV-like I cells. Left, average cross-correlation across all pairs; shaded region denotes 95% confidence interval. Right, histogram of the lags of the troughs (for SST-E correlations) and peaks (for PV-E correlations). **b**, Schematic of the three-population recurrent network model. **c**, Two effective parameters govern network state. Left, phase diagram of the network state; increasing SST inhibition decreases *η*_eff_ and leaves *σ*_eff_ unchanged. Right, definitions of the two effective parameters. *M* variables denote connection means with E and P in the subscripts denoting E and PV-like populations, *σ*^2^ denotes the connection variances, *I*_eff_ denotes the net constant input to E cells (including SST inhibition), and *F*_eff_(0) denotes the variance of their effective spatial input. **d**, Example network simulation as an agent runs around a circular track. Top, location of the agent during the simulation. Bottom, normalized firing rates of 100 example E cells. E cells are sorted by the peak of their tuning curve calculated in the no stim condition. Boxed regions denote pauses, and salmon bars moments when SST-like cells were stimulated to increase SST inhibition. **e**, Sharpness of the spatial correlation function under high SST inhibition as a function of network size, for networks with high and low recurrence. **f-h**, Neural correlations as a function of distance in both the model and the chickadee data. Correlations in **h** are normalized by the average zero-distance correlation of the place code, as in Chettih et al.^30^ **f**,**g**, Spatial correlation functions for networks in the parameter regimes marked in **c** calculated via mean-field theory. **h**, Normalized correlation of neural activity between pairs of visits and cache-retrieval pairs occurring at various distances apart. Error bars are bootstrapped SEM across n=54 sessions. **i**, Activity of E cells during the SST-like stimulation periods of **d.** Blue region: spatial correlation of a network without recurrence under SST stimulation, centered on each cell’s place-field peak; active cells outside the blue region fire out-of-field. **j**, Firing rates of simultaneously recorded E neurons during two cache-retrieval pairs (data reanalyzed from Chettih et al.^30^).

Based on these observations, we made two assumptions (Fig. 2b). We assumed that E and PV-like cells are strongly and bidirectionally coupled, with stronger connections between the two cell classes than within the classes. This type of recurrent coupling in an E/I network would account for the nearly zero-lag correlation^34^. We also assumed that SST-like cells provide asymmetric inhibition to E cells, which would explain their lagged anticorrelation.

To characterize the spatial correlation of activity, we used mean-field theory. In a large network with random connections, this theory shows that some properties of activity correlations depend only on the means and variances of synaptic weights^35–37^. In the general case, defining a three-population network requires over 20 parameters: 18 to describe means and variances of all the pairwise connections, plus at least several more to describe external inputs. Fully exploring such a large parameter space is not feasible. Thankfully, the problem greatly simplifies under our two assumptions about the network – the strong E/I connectivity and the asymmetry of SST-like connections. Using analytical derivations, we showed that some key properties of this network depend on only two parameters (Fig. 2c). One parameter (“effective recurrence”) scales with the variance of synaptic weights in the E/PV circuit. The other parameter (“effective net input”) scales with external input into E cells; it decreases with increasing SST inhibition. We can therefore study our circuit in a tractable, small parameter space.

Our three-population network indeed produced barcodes (Fig. 2d). This happened under two conditions: high recurrence of the E/PV circuit and high inhibition by SST-like cells. Both conditions were necessary. If recurrence was too low, external inputs dominated the network, and activity resembled the smooth place code provided by those inputs (Fig. 2e,f). If recurrence was high but inhibition too low, the network produced chaotic dynamics^31,35^ (Fig. 2c,d). The network still reproduced some spatial structure of its inputs, but recurrent connections drove strong deviations from the pure place code. However, unlike barcodes these chaotic fluctuations were not repeatable, and time-averaged activity still looked like a smoothly varying place code. Only under a combination of high recurrence and strong inhibition did activity achieve the required properties. Neurons fired at exceptionally high firing rates, often outside their conventional place fields (Fig. 2d; Extended Data Figure 2). Activity patterns were highly distinct even between adjacent locations, but identical across multiple repeats of the same location. The resulting spatial correlations were strong, but decayed sharply with distance (Fig. 2e,g). In other words, these patterns resembled the chickadee barcodes (Fig. 2h-j).

Our model relies on a key mechanism: the transition from chaos to fixed points. This transition explains why activity becomes more correlated during caching in chickadees. Our theoretical finding is that external inhibition can cause such transitions to happen in strongly recurrent networks. This transition out of chaos is accompanied by the sharpening of the spatial correlation, which also replicates observations in caching chickadees.

Crucially, this sharpening is not due to the place code becoming tighter. Rather, networks in this regime produce patterns unrelated to the place code, which is evident in cells firing well outside of their place fields (Fig. 2i; Extended Data Figure 2). A major reason for this out-of-field firing is that our network drives E cells with two independent spatial inputs: one direct and one indirect via SST-like cells. The latter input is gated on only when SST-like cells are active, causing E cells to change their spatial tuning during caching. Thus, in addition to stabilizing and sharpening activity, SST-like cells may play a role in driving out-of-field firing. Altogether, our results imply that SST inhibition during caching could be a mechanism for turning on barcodes in a recurrent E/PV circuit.

## Inhibitory circuit motifs in the hippocampus

Our model makes clear predictions about the connectivity of the chickadee hippocampus. One prediction is that SST-like cells should provide highly asymmetric inhibition to E neurons. In other words, this inhibition should not be strongly balanced by reverse E-SST excitation. In contrast, E and PV-like cells should have relatively balanced mutual connections. This is the key difference between PV- and SST-like cells that underlies their divergent functions in the network. The other prediction is that mutual connections between E and PV-like cells should be relatively strong, compared to the within-class (E-E and PV-PV) connections. These connections in our model are required for the high-recurrence regime that replicates chickadee data (Fig. 2).

We wanted to test these predictions by measuring putative synaptic connections between cells. Spike trains of two connected cells should have a characteristic sharp, asymmetric deviation in their cross-correlogram (CCG) at synaptic latencies (∼1–2 ms)^38,39^. This is a data-hungry method: the more cells and spikes are recorded, the more synapses are detected. We therefore obtained a new dataset, in which we recorded the chickadee hippocampus for long periods of time. We also adapted high-density Neuropixels probes for use with the “semi-acute” method previously developed in small birds^30,33^. We then detected CCGs that contained putative connections (Fig. 3a; Extended Data Figure 3), using a convolutional network trained to identify asymmetric peaks at synaptic latencies^40^. We fit synaptic kernels to these CCGs to measure the transmission strength of each synapse – i.e. the average number of postsynaptic spikes added or subtracted in response to a presynaptic spike. We separately fit symmetric peaks near zero that were likely caused by common inputs into cells.

**Figure 3.**
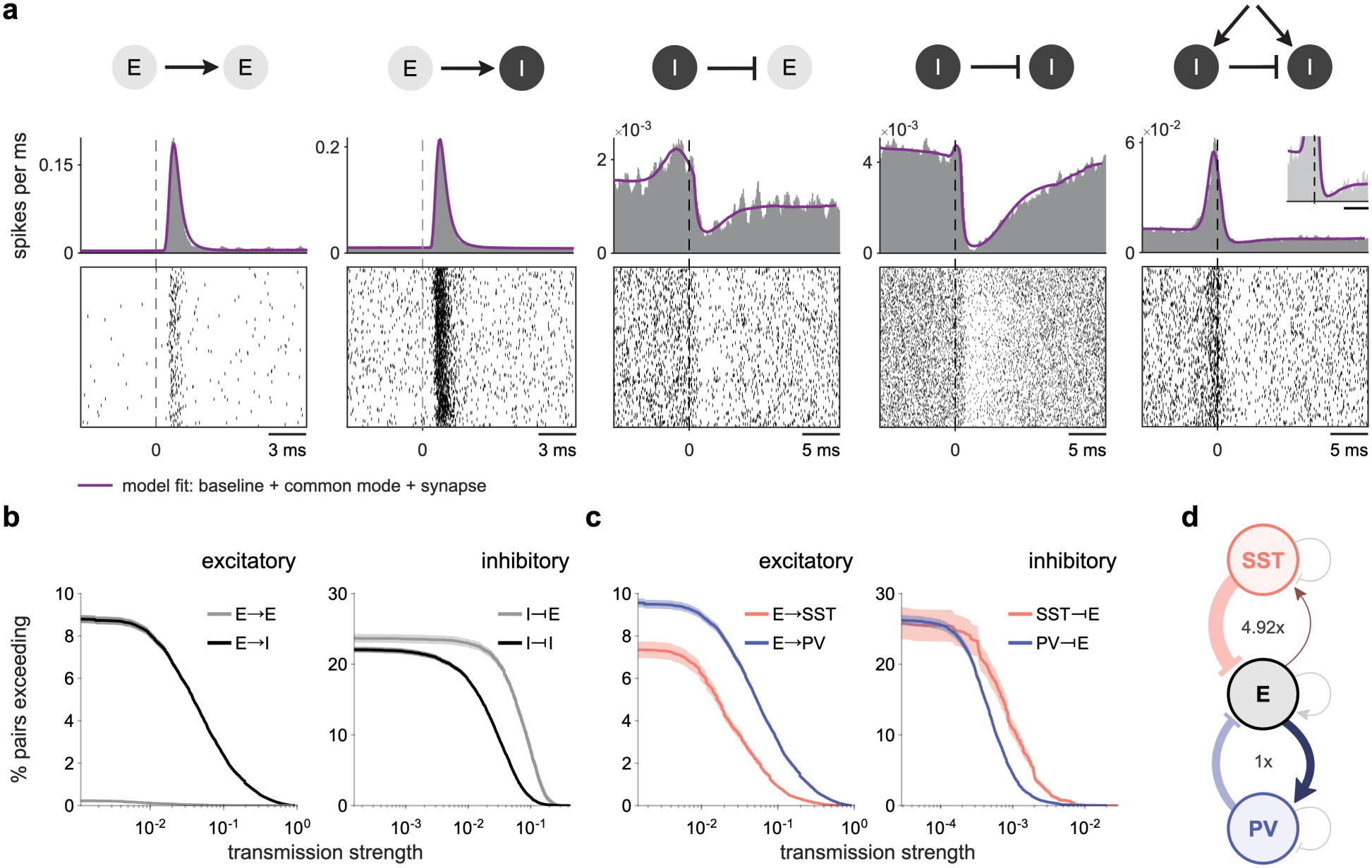
Inhibitory circuit motifs in the hippocampus. **a**, Example spike rasters and CCGs of detected E and I connections. Dashed line in each case is the time of the presynaptic spike. Purple line, a parametric model fit that captures structure in CCGs using a slow baseline and fast components (common and synaptic). The examples highlight excitatory connections between E-E and E-I cells, and inhibitory connections between I-E and I-I cells. The rightmost example is an I-I connection with synchrony surrounding the zero lag, reflecting common input; inset zooms in on the trace to show detail. For clarity, rasters omit rows that contain zero spikes; therefore only CCGs, not rasters, accurately convey firing rates. **b**,**c**, Cumulative distribution functions over transmission strengths, plotted as 1-CDF to indicate the percent of pairs exceeding a given strength. In all cases, most pairs are unconnected. Transmission strength is defined as the average change in postsynaptic spiking per presynaptic spike in the synaptic window of a detected connection. For the comparison of I-E and I-I connections in **b**, this change is instead expressed as a fraction of the baseline firing rate, to account for the higher firing rates of I cells. Stronger transmission corresponds to larger positive values in the case of both excitatory and inhibitory connections. Shaded intervals are standard errors of the CDF statistic. **d**, Schematic of the findings. The network is dominated by I-E to E-I connections, with SST-like cells providing more asymmetric inhibition relative to PV-like cells.

The problem with any CCG-based method like ours is that it can be unreliable in detecting any given synapse. Due to sampling noise, this problem is worse for CCGs with fewer spikes, which biases any comparison of populations that have different firing rates (e.g. PV- and SST-like cells). To solve this problem, we first performed a power analysis that could simulate a connection of any given strength in any given CCG. For every connection detected in the data, we repeated the simulation 1000 times and determined how likely we were to have detected a connection of that strength. Using a method from survey statistics^41^, we then compensated all connections by their detection likelihoods. This method provably converges onto the true distribution of synaptic transmission strengths across the population. For limited data, it also provides confidence intervals on the estimated distribution.

We noted that recurrent connections between E and I cells are unusually strong in the chickadee (Fig. 3a,b). E-I connections regularly exceeded a transmission strength of 0.2, with some outliers exceeding 0.9. By comparison, a strength of 0.2 would be an outlier in the mouse hippocampus^39^ (Extended Data Figure 4). I-E connections were also notable (Fig. 3a,b). In other species, these connections are notoriously difficult to detect and often left unanalyzed^38–40^, but in the chickadee they were common and strong. In comparison, E-E and I-I connections were weaker and more in line with those in other species (Fig. 3a,b). Thus, as suggested by our model, the chickadee hippocampus appears to be dominated by connections between E and I cells.

Our analysis also detected large differences between PV-like and SST-like cells, both in the raw and in the statistically corrected measurements. Excitatory E-PV connections were more prevalent than E-SST connections (Fig. 3c). Although our model does not contain any E-SST connections, we showed that this assumption can be somewhat relaxed (Extended Data Figure 2). The pertinent result is that across the population, E-PV transmission was 2.62-fold stronger than E-SST transmission. This difference was inverted for the I-E connections: SST-E transmission was 1.88-fold stronger than PV-E transmission (Fig. 3c). Together, these results show that SST-like cells have a less balanced pattern of connectivity with E cells: they provide stronger inhibition, but receive weaker excitation. The ratio of inhibitory to excitatory transmission (i.e. asymmetry of inhibition) was 4.92-fold higher for SST- than for PV-like cells (Fig. 3d). These differences in connectivity with E cells confirm the other key theoretical prediction of our model.

## SST-like firing precedes barcodes

Our results suggest that SST inhibition is a switch that drives barcode production in the hippocampus. These results inspire another prediction: SST-like activity should precede, on a moment-by-moment basis, the barcode activity in the hippocampus. A related prediction is that, across events, the level of SST-like firing should correlate with the strength of barcode reactivation. We tested both of these predictions. For each caching event, we constructed the average population activity vector. We then measured “reactivation” as the similarity of this vector to activity at other moments in time.

The strongest transient reactivation occurred (in decreasing order) during retrievals, checks, and visits at the same site (Fig. 4a). Reactivation was nearly absent during events at adjacent sites. These measurements indicate that reactivation was dominated by the barcode, which is highly site-specific during site interactions and weak during visits when the bird is not interacting with a site^30^. Consistent with our predictions, transient activity of SST-like cells followed the same pattern: it was the strongest for retrievals, intermediate for checks, and the weakest for visits (Fig. 4a). For each event type, SST-like activity preceded barcode reactivation by 17– 33 ms (Fig. 4b,c). For some events, reactivation outlasted or otherwise did not match the time course of SST-like activity (Fig. 4a). Thus, even if SST-like activity triggers barcode reactivation, our simple model does not account for some additional network dynamics. To rule out confounds caused by these dynamics, we confirmed that SST-like activity preceded barcodes even in data analyzed exclusively around event onsets (Extended Data Figure 5).

**Figure 4.**
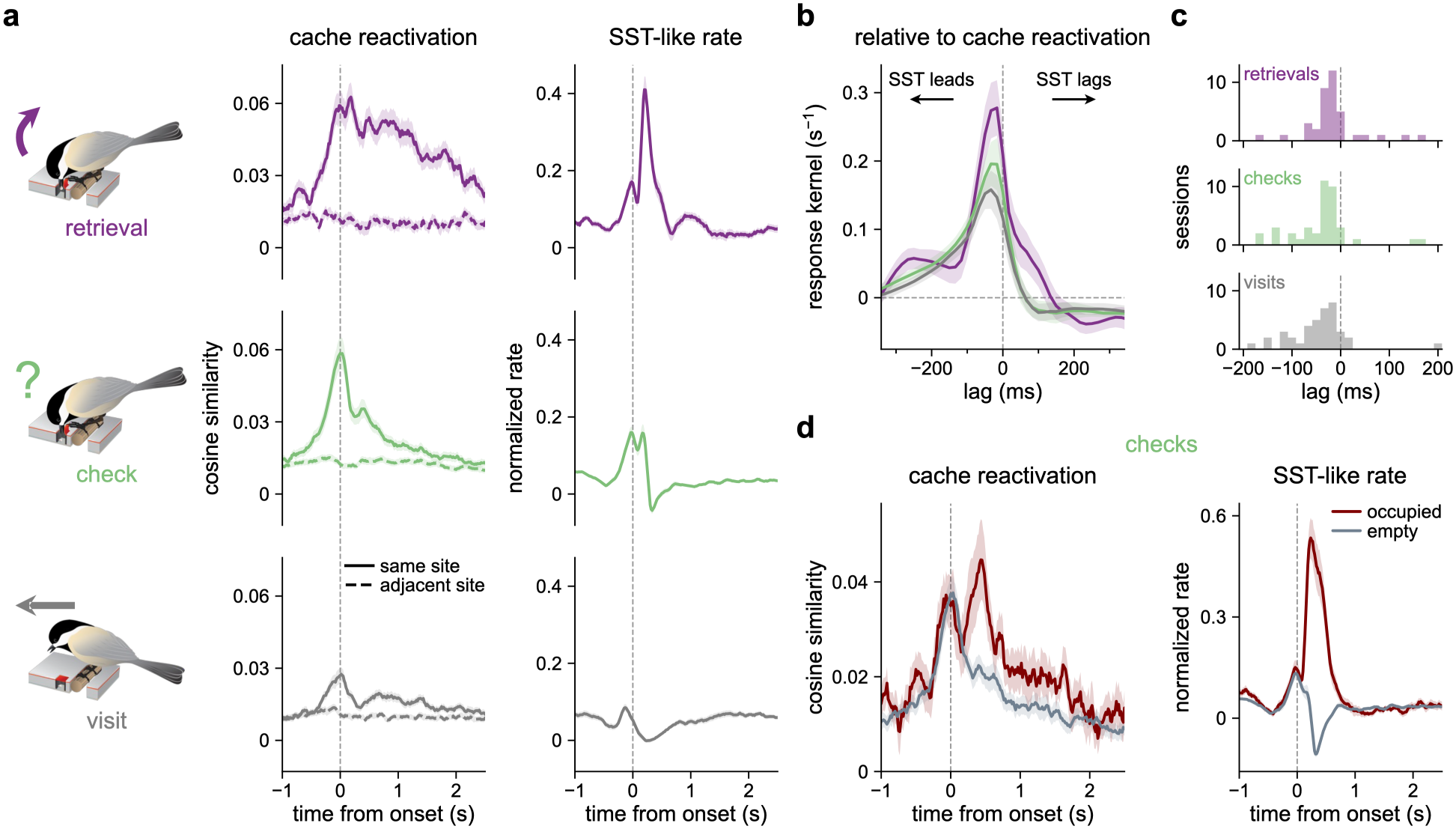
SST-like firing precedes barcodes. **a**, Mean cache reactivation and SST-like firing rate across various events. Left, average cosine similarity between E/PV activity during a cache and during a retrieval, check, or visit. Cosine similarity was calculated by comparing the mean firing rate during a cache with activity in short time bins during one of the three event types occurring at either the same site as the cache (solid line) or at an adjacent site ∼5 cm away (dashed line). Right, mean normalized SST-like activity for each of the three event types. Solid lines denote the mean and shaded regions bootstrapped standard errors across n=42 sessions. **b**, Normalized response kernel mapping SST-like population firing rate to cache reactivation, showing increases in SST-like activity preceding cache pattern reactivations. Response kernels were estimated for each session via least squares with a smoothness penalty, using single-trial reactivations and SST-like activity. Solid line denotes the mean and shaded region the bootstrapped standard error across n=42 sessions. **c**, Distribution of peak time lags for each session’s kernel (note that 2–4 sessions had peaks outside of the ±200 ms range plotted here). **d**, Mean cache reactivation and SST-like activity during checks in which there either was or was not a seed in the site (occupied and empty, respectively). Solid lines denote the mean and shaded regions bootstrapped standard errors across n=27 sessions in which there were at least 20 occupied checks.

Differences between different event types can further confound our conclusions. We therefore performed additional analyses within a single event type. We took advantage of the fact that chickadees check not only sites occupied by caches, but also empty sites^30,42^. Although “occupied checks” and “empty checks” are nearly identical actions, they differ in barcode reactivation. Both feature an initial increase in barcode strength, but only occupied checks have a second increase in barcode immediately after the chickadee opens the cache site (Fig. 4d). Consistent with our predictions, occupied checks were accompanied by a secondary increase in SST-like activity (Fig. 4d).

## DISCUSSION

The chickadee hippocampus is a neural circuit under extreme demands of memory. In the wild, birds create thousands of caches at scattered, unmarked locations^43,44^. Their forested environment is large and cluttered, yet they return to their caches with centimeter precision. Our hypothesis is that any process contributing to memory would be exaggerated and highly apparent in such a specialized animal. It is therefore intriguing that the chickadee hippocampus is dominated by unusually strong connections of I cells. These cells feature two distinct patterns of connectivity with E cells, and the resulting circuit operates in a unique dynamical regime not yet described in other systems. We hypothesize that this regime is adapted for storing large numbers of memories.

Connections between E and I cells have been studied extensively in other species^13,38,39,45^. The typical proposed role of I cells is to shape the activity of E cells – for instance, by sharpening their tuning^12^ and generating oscillations^14,46^. By driving competition between E cells, I cells also cause different input-driven activity patterns to become less correlated. This process has been proposed as a mechanism of pattern separation in the hippocampus^1,45,47^. In our model, E and PV-like cells perform a similar kind of decorrelation. However, an isolated E/PV circuit by itself fails to replicate chickadee data: it produces patterns that are either too similar to the place code or unstable. Previous work on a similar problem has proposed solutions requiring strong and rapid plasticity in the circuit^31^. We show that another solution is to use a second source of inhibition. This solution is suggested by data: in chickadees, a special class of feedforward SST-like neurons fires specifically during caching and retrieval. Under SST inhibition, activity is scrambled and uncorrelated across different locations, but is also stable and highly repeatable. This is an unusual dynamical regime, but it is reminiscent of the chickadee hippocampal “barcoding”^30^. Our results show that inhibition is a biologically realistic way of switching between a smooth place code and uncorrelated barcodes.

An important note is that our model explains how barcodes could be generated, but does not explain memory itself. Previous work has hypothesized how barcodes could be useful for memory^30,31^. One idea is that some fast plasticity mechanism binds neurons participating in a barcode with downstream cells that represent food^31,48^. Spatial inputs trigger barcodes, which then drive these downstream readout neurons. Because barcodes are extremely uncorrelated, this setup minimizes interference between large numbers of memories. According to our results, an inhibitory SST-like input could switch this kind of a circuit into a “barcode state” and thus trigger memory recall. However, we do not yet have data on any downstream readout neurons, so this aspect of the model remains speculative. Another note is that barcodes are different even between multiple caches at the same location^30^, suggesting that they represent specific episodic experiences. We have not yet explained this aspect of the data: because our network has fixed connectivity, it always produces identical barcodes given the same spatial inputs. One potential solution is that from one cache to the next, some plasticity mechanism changes the network. More experimental and theoretical work is needed to test this idea.

A natural question is whether our circuit motif is general to hippocampal systems or a unique chickadee specialization. Unfortunately, our understanding of vertebrate homologies is still quite limited. Although the two I cells we described are strikingly similar to mammalian PV and SST cells, their actual homologues are unknown. In fact, PV and SST are unlikely to be ideal markers for our cells because these two genes are co-expressed in avian neurons^49^. We also do not know which subregion of the mammalian hippocampus, if any, might be similar to our recorded circuit. That being said, many observations in mammals are reminiscent of the chickadee hippocampus. Although memory research has often focused on E-E connectivity, recent work shows that connections between E and I cells are the dominant source of synaptic transmission in the hippocampus^39,45^. Many I classes are known in mammals – some with more asymmetric and some with more balanced connections with E cells^5,45,50^. I cells show transient changes in activity – in some cases in opposite directions for different cell types^14,25,33,51^. There is a concrete possibility that other hippocampi include circuit motifs like the one we found in chickadees. Differences between species may be quantitative, rather than qualitative.

The key advantage of the chickadee system is that it allowed us to record neurons during highly specific moments of memory storage and recall. These moments revealed dramatic differences between I cells that were otherwise not observable in the data. Chickadee I cells diverge at other behaviorally important time points as well, including saccades during visual search^33^. This principle likely extends to other species. In fact, mammalian I cells also show large and transient changes in firing at certain behaviorally salient points^10,22–25^. Perhaps experiments that focus on memory-related time points could reveal mechanisms similar to those we described in chickadees. More broadly, our work emphasizes how specialized behavior can be a powerful causal tool for understanding circuits at the level of their individual components.

## ACKNOWLEDGEMENTS

We thank S. Weber for technical assistance; K. Miller and Aronov laboratory members for helpful discussions; the Black Rock Forest Consortium, J. Scribner and Hickory Hill Farm, and T. Green for fieldwork support; and J. Kuhl for the chickadee illustrations. Funding was provided by the National Institutes of Health (NIH) grant T32MH126036 (A.J.W.), the NIH grant K99NS136846 (S.N.C.), the NIH grant RF1DA060772 (A.L.-K.), the Simons Foundation (L.F.A.), the Gatsby Charitable Foundation (A.L.-K. and L.F.A.), and the Howard Hughes Medical Institute (D.A.).

## EXTENDED DATA

**Extended Data Figure 1.**
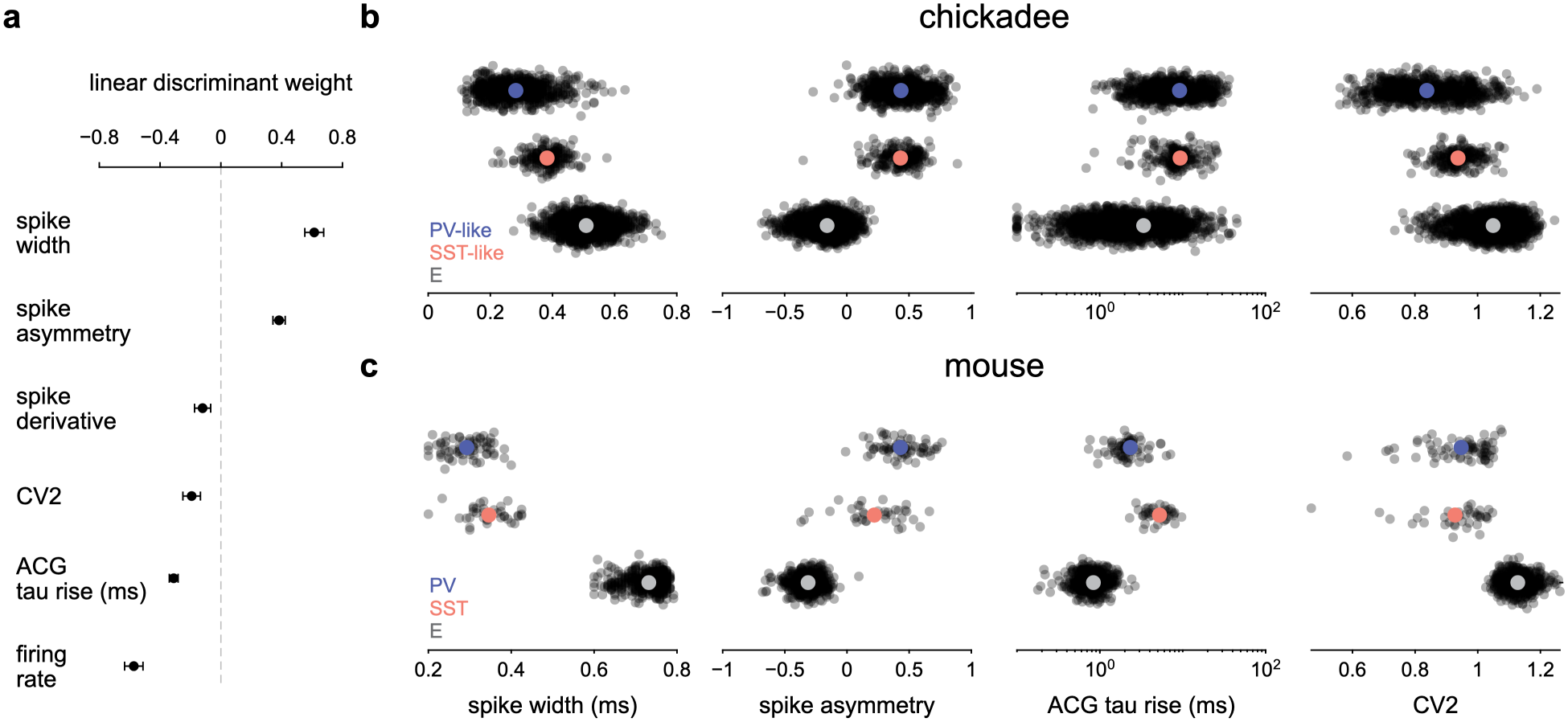
Physiological properties of I cells. **a**, Linear discriminant analysis weights associated with the analysis in Fig. 1h. Error bars are bootstrapped SEM, obtained by fitting the model 1000 times on randomly sampled sets of the 1346 I cells. **b**, Distributions of four physiological metrics in E, SST-like, and PV-like cells. Large dots are averages. **c**, The same four metrics measured in optogenetically identified E, SST, and PV cells recorded from mouse CA1^21^.

**Extended Data Figure 2.**
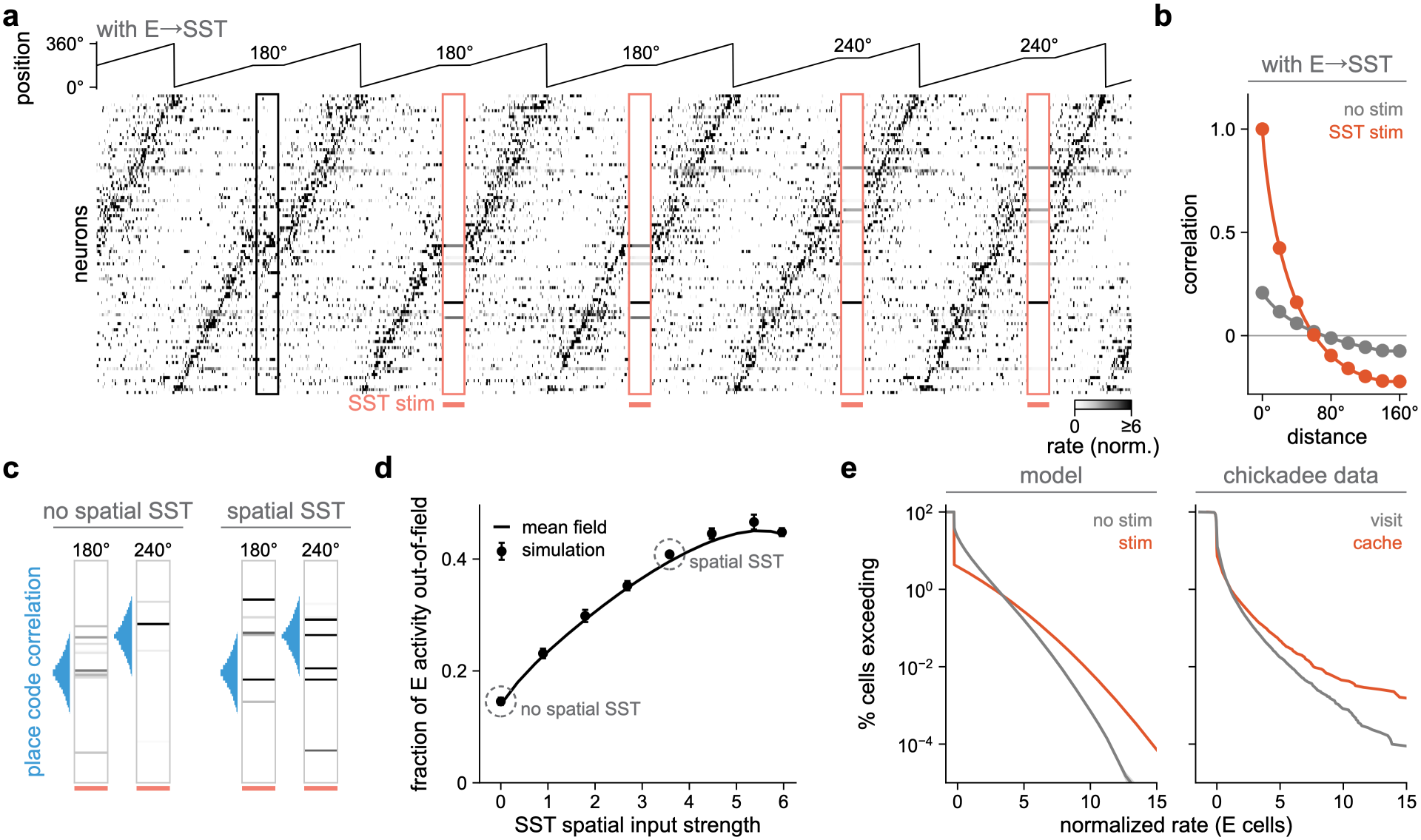
Additional modeling results. **a,b**, Stimulating SST-like cells halts chaos even when weak E-SST connections are included (*M*_SE_ = 1, *σ*_SE_ = 0.6, *I*_c_^SST^ = 6.25 during stimulation, remaining parameters as in Fig. 2d; S and E in the subscripts, and SST and E in the superscripts, denote SST-like and E populations). **a**, E activity in an example network. Rates are normalized as in Fig. 2d. **b**, Spatial correlation function of the network with E-SST connections calculated via mean-field theory. The network still shows strengthening and sharpening of the correlation by SST inhibition. **c,d**, Spatial inputs into SST-like cells cause E cells to fire in the high-inhibition state, even when their place field is at a different location. **c**, Example population vectors for networks in the high-inhibition state at two locations of the circular environment. Network parameters are as in Fig. 2i with *I*_c_^E^, *F*_E_(0), and *M*_ES_ adjusted in the left network so that the network remains at the same point in the phase diagram. Cells show more out-of-field firing when SST-like cells receive spatial inputs. **d**, For the chosen set of parameters, fraction of E activity in the high-inhibition state that comes from cells firing at a location in which they do not have a place field. Line denotes the mean-field prediction, and markers denote the mean and SEM over network simulations. Dashed gray circles mark the parameter regimes of the two networks in **c. e**, Complementary CDFs for the E population’s normalized firing rates. Left, model. Right, chickadee data (data reanalyzed from Chettih et al.^30^). In both cases, the high-inhibition (caching) state creates a heavier tail of E firing rates. In the model, this comes from the spatial inputs onto SST-like cells (parameters are as in Fig. 2d, with the caveat that the variance of the spatial input to SST-like cells is 5 rather than 3.58, with *I*_c_^E^, *F*_E_(0), and *M*_ES_ adjusted as in **c**).

**Extended Data Figure 3.**
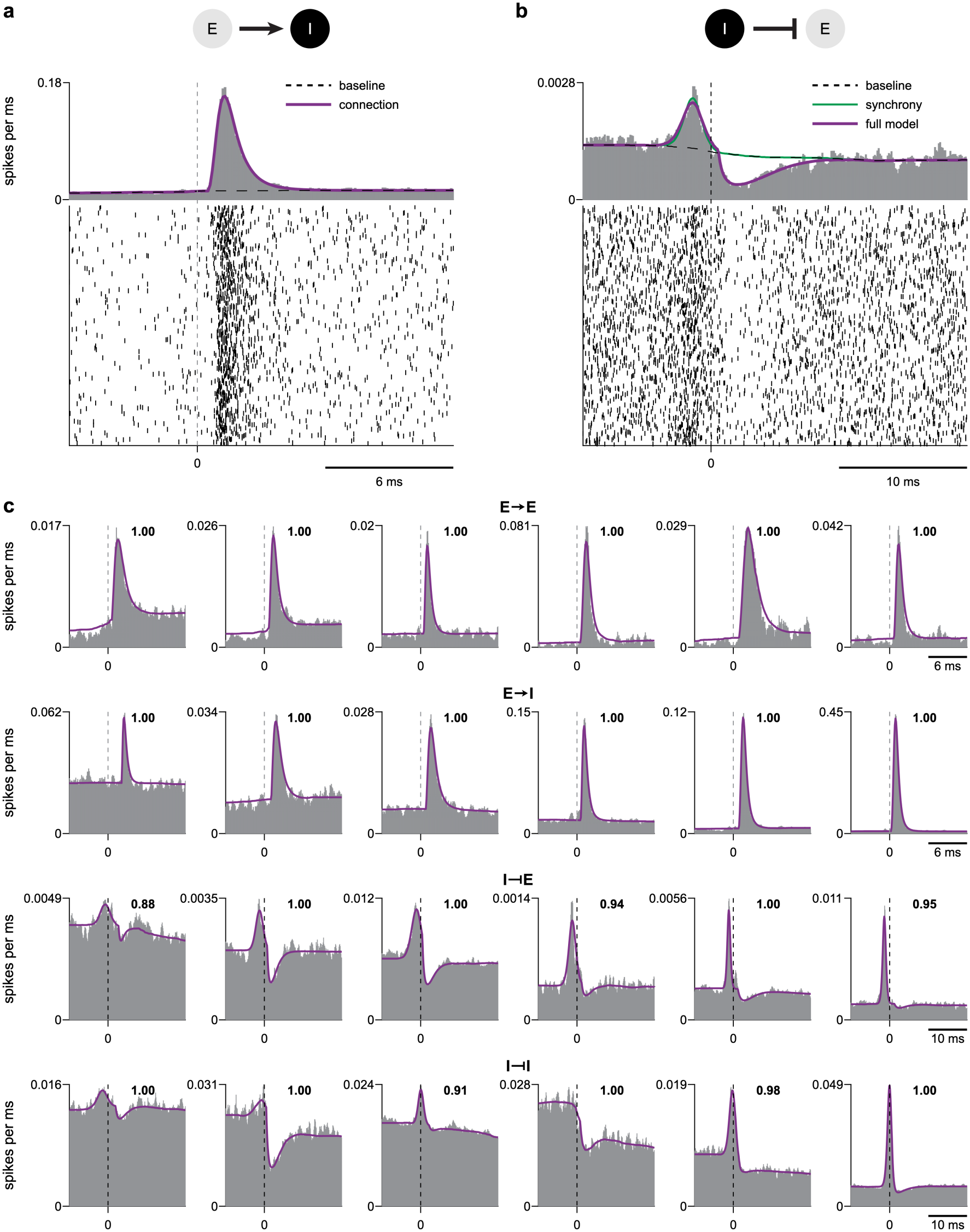
Additional cross-correlogram examples. **a**, Raster and CCG of an example E-I connection. We estimated slow baseline structure (dashed black line) by median filtering the CCG, and the synaptic connection (purple line) by fitting a parametric model with the baseline as its offset and a fast term to capture the connection (a decaying exponential). We used this model to quantify all excitatory connections. **b**, An example I-E connection. We captured fast, zero-lag synchrony using a Gaussian term (green line), and the full CCG with a model that combined the baseline offset, fast synchrony, and synaptic terms (purple line). We used this full model to quantify all inhibitory connections. **c**, Example CCGs and model fits of detected E-E, E-I, I-E, and I-I connections. The bold numbers reflect the fraction of samples from the model that were detected as connected in our power analysis. We used these values to reweight transmission strengths of connections to account for their detectability.

**Extended Data Figure 4.**
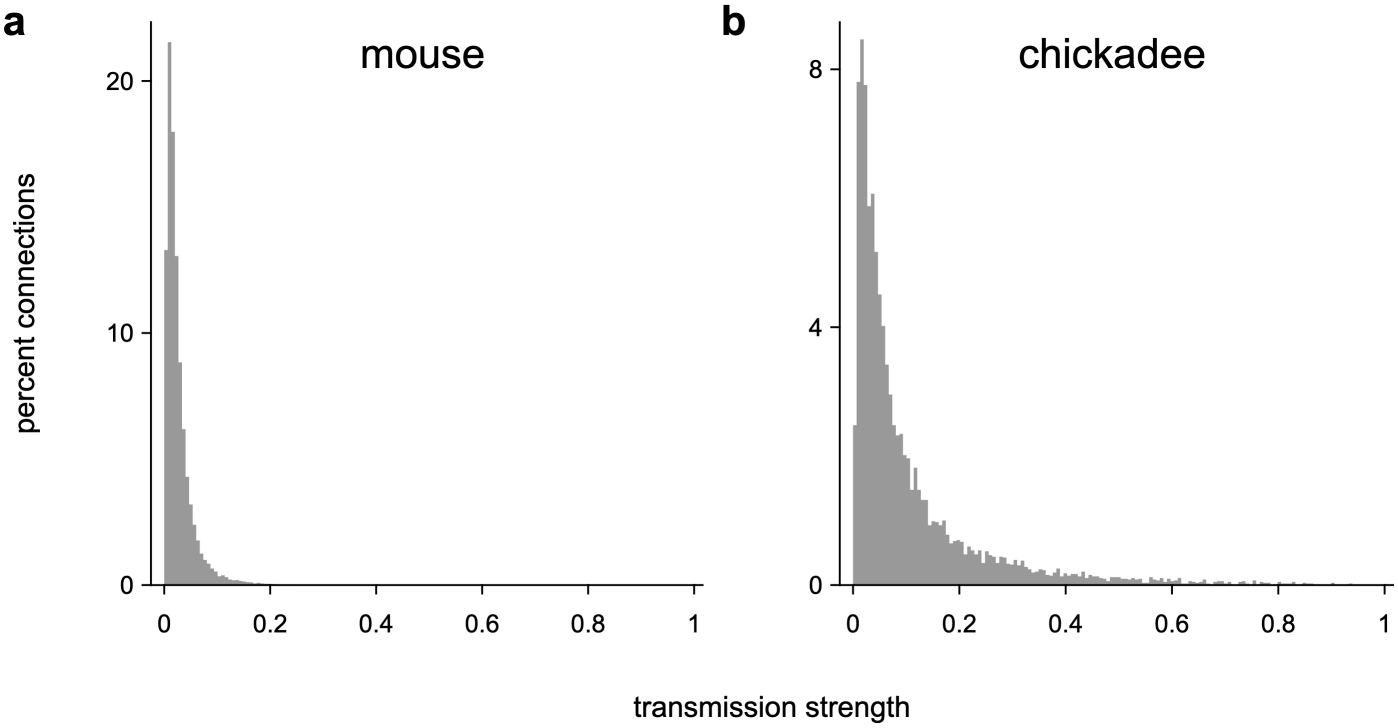
Species comparison. **a**, Distribution of E-I synaptic transmission strengths in mouse CA1^52^. **b**, The same distribution in the chickadee hippocampus.

**Extended Data Figure 5.**
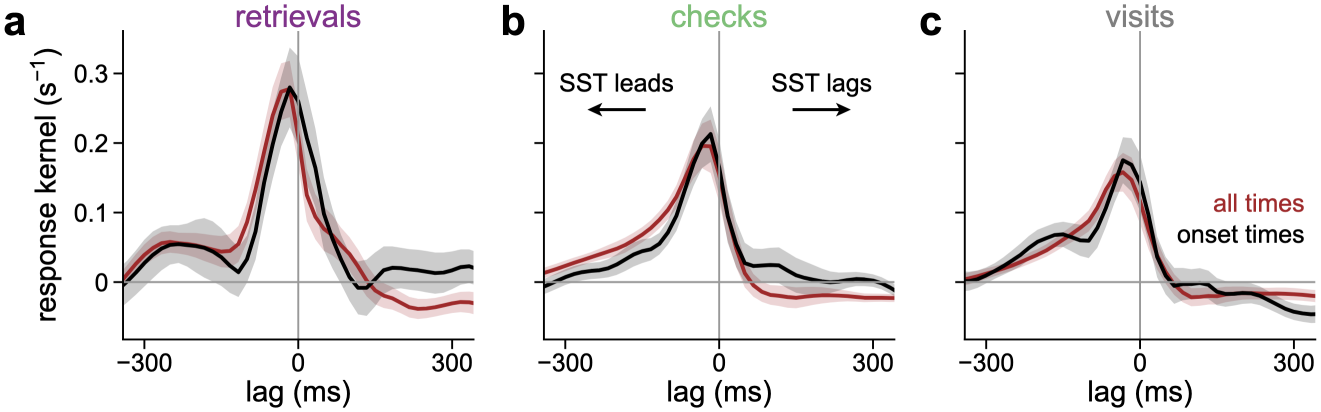
Additional analyses of barcode reactivation. **a-c**, Analysis of Fig. 4b (red traces), and the same analysis but restricted to times up to 250 ms following event onset (black traces). The fact that the peak remains to the left of zero suggests that the relation reported in Fig. 4 is not an artifact of offset-related activity (e.g. reactivation signal lingering longer than the SST-like activation).

## SUPPLEMENTARY METHODS

### Datasets

To quantify physiological and caching-related features of interneuron activity, we used a published dataset optimized for a high number of caches (“grid” dataset^1^). Briefly, these data consist of electrophysiological recordings (54 sessions, ∼2.5h) from the hippocampus of 5 black-capped chickadees during seed caching into 128 sites in a custom-designed grid arena (∼118 caches per session). We analyzed four distinct action types: the placement of a seed into a cache site (“caches”), its retrieval at a later time (“retrievals”), the inspection of a cache site’s contents (“checks”), and movement through a cache site’s location without interaction (“visits”). Details of how these actions were identified and all other preprocessing steps associated with this dataset are described in Chettih et al.^1^ To measure synaptic connectivity, we collected a novel dataset optimized for long recording durations (“sleep” dataset; 35 sessions, ∼4.5h in duration in 3 birds).

We used the grid dataset in all analyses shown in Figures 1, 2, and 4, and we relied on the sleep dataset for analyses shown in Figure 3.

In the next section, we describe the experimental details associated with the sleep dataset (subjects, behavior, surgery, electrophysiology, and preprocessing).

### Experimental details

#### Subjects

All procedures were approved by the Institutional Animal Care and Use Committee at Columbia University. The study was conducted using three adult black-capped chickadees (*Poecile atricapillus*) collected at various sites in New York State under federal and state scientific collection licenses. Prior to the start of experiments, birds’ primary wing feathers were clipped to prevent flight, they were single housed, and adjusted to a reversed “winter” light cycle (9h light, 15h dark). Experiments took place towards the start of their dark cycle. All birds underwent electrophysiological recordings during a food-caching task and prolonged periods of rest.

#### Behavioral experiments

Birds were habituated to a custom-designed arena with cache sites arranged circularly, as described previously^1^. A single motorized feeder at the center gave chickadees access to sunflower seeds, which they either consumed or cached in one of 32 sites. Behavioral sessions ended as soon as birds made 5-10 caches, which was enough to estimate cache modulation in interneurons (see below). After this point, birds were transferred to a 3D-printed enclosure equipped with an infrared light strip and a single perch site. A USB camera monitored the bird at all times. Lights were switched off to promote sleep, which allowed us to record neural activity for many hours.

#### Surgery

We implanted silicon probes in two surgeries^1,2^. Birds were food deprived 20-30 minutes before the start of each procedure, anesthetized with isoflurane (1.5% in oxygen), and head fixed on a heating pad in a modified stereotax with ear bars and a beak clamp. Their head was pitched down to -30° relative to the horizontal plane. Birds received an intraperitoneal injection of dexamethasone (2 mg/kg) and hourly injections of sterile saline (0.4ml) to maintain hydration levels.

##### 1) Base implant

During the first procedure, we implanted a custom-designed base implant and temporary housing to gradually accustom birds to additional head weight. Birds received a single intraperitoneal injection of buprenorphine (0.05 mg/kg). Head feathers were plucked and the skin over the incision site was cleaned with 70% ethanol and betadine. The probe implant site was marked on the left hemisphere at 3.6 mm anterior and 0.6 mm lateral relative to lambda, and a small craniotomy was drilled over the contralateral cerebellum for a silver ground wire (0.005” diameter). A 3D printed base was centered on the midline at 3.1 mm anterior to lambda (3M RelyX Unicem). A temporary cap with a screw hole was attached to the base. Birds recovered for ∼2 weeks. At least 5 days post op, we added a 1g screw to the housing.

##### 2) Probe implant

During a second procedure, the temporary housing was removed, and 2×2 mm outer and 1×1 mm inner craniotomies were drilled over the skull location marked during the first surgery. After a durotomy, a 3D printed insert was cemented over the brain’s surface^1^. The probe shanks were positioned antero-posterior ∼0.2 mm over the brain’s surface at a 10° angle, such that the base of the nanodrive rested over the right hemisphere. The insert was filled with Dura-Gel (Dow Corning 3-4680 Silicone Gel), and the nanodrive base was cemented onto the skull. The protective housing together with the headstage were placed over the skull base, and the ground wire was coupled to the external reference/ground of the flexible cable. The entire assembly (drive, probe, headstage and housing) weighed 1.37g.

#### Electrophysiology

To maximize cell yield, we adapted Neuropixels 2.0 (IMEC) for hippocampal recordings in chickadees. We sharpened each probe (Narishige EG-45) before attaching it to an aluminum nanodrive (Cambridge NeuroTech). We connected the external ground and reference (Phoenix Wire) and connected these to the cerebellar ground during the probe implant. We collected wideband neural data at 30kHz using the OneBox system, and ran the acquisition cable through a commutator (Doric, 24 contacts) to prevent twisting. To minimize forces exerted by the cable, we equipped it with a fine elastic string attached at 3 points. Prior to the start of recordings, the probe was descended ∼1mm into the brain and allowed 45-60 minutes to settle. We then recorded a 90s survey of spiking activity (SpikeGLX software) on the lowest 4 banks of the probe and selected 384 hippocampal channels for the recording. We acquired data from these channels using the OpenEphys GUI. At the end of each session, we fully retracted the probe outside of the brain^1^.

#### Neural data preprocessing

We spike sorted all recorded sessions using Kilosort 4 via SpikeInterface^3,4^. Briefly, we corrected each recording session’s inter-channel sampling offsets, saved the data as int16, and then ran Kilosort 4 with default parameters: 2 s batches, 300 Hz high-pass, common average reference, whitening over 32 channels, universal templates re-computed from the data, rigid drift correction (one block), detection thresholds 9 and 8, and cluster merging with ACG and CCG thresholds of 0.2 and 0.25.

After sorting, we labeled each cluster as neuronal, non-somatic or noise using Bombcell^5^. Parameters were set to their default values, except for the following two metrics: maxWvBaselineFraction (0.5) and refractory period (estimated from 1 to 3 ms in 0.25 ms steps). The neuronal group consisted of “multiunit” and “good” clusters. We relaxed these assignments, and labeled multiunits as good if all of the following held: Kilosort 4 assigned a contamination percentage of at most 30%, the cluster had more than 300 spikes, maintained a presence ratio above 0.45, and its firing rate ratio was at most 10 between the first and second half of the recording. We inspected each of these putatively good clusters in Phy2 software^6^, and relabeled back to multiunit in case of excessive drift, a sparse autocorrelation histogram, or contamination with similar clusters. We stored the spike times and metrics associated with the final set of “good” clusters using Cell Explorer^7^.

The average yield was 212 cells per session, with 164 and 270 as the 25^th^ and 75^th^ percentiles.

### Analysis

#### Cell type classification

We used Cell Explorer to extract the following features for cell-type classification: spike width, spike asymmetry, firing rate, coefficient of variation, and the autocorrelation rise time^7^. In addition, we computed a spike derivative metric, defined as the logarithm of the peak-to-trough amplitude ratio of the waveform derivative^2^. We fit a two-component Gaussian mixture model to these features, and retained cells with at least a 0.9 probability assignment at Mahalanobis distances within the 99th chi-square quantile of their assigned cluster centroid. This approach rejected 11.5% and 7.9% of cells as outliers in the grid and sleep datasets, respectively. Based on average firing rates and spike waveforms, the two fitted clusters corresponded to putative excitatory and inhibitory cell types^8^.

#### Behavioral modulation of interneurons

We explored the modulation of interneuron firing rates by three behavioral variables: 1) speed, 2) location in the arena, and 3) caching. For 1), we measured speed in cm/s by smoothing the bird’s head displacement across successive camera frames (1/60s) with a 1s kernel. We binned and smoothed spike trains in the same way, and computed the Pearson correlation between the two timeseries. For 2), we computed each cell’s per-spike information about location in the arena as ∑ *p*_*i*_(*λ*_*i*_⁄*λ*)log_2_(*λ*_*i*_⁄*λ*), where *p*_*i*_ was the probability of occupying spatial bin *i, λ*_*i*_ the firing rate in spikes per second, and *λ* the average firing rate^9^. We binned the bird’s spatial location into 1cm bins, and discarded camera frames where speed fell below 5 cm/s. We shuffled the behavioral data relative to the spike train of each neuron 1000 times to compute the distribution of information scores expected by chance and expressed the observed value as a z-score relative to this distribution. For 3), we defined cache modulation as the logarithm of the ratio between the average firing rate at cache offset (-0.1 to 0.5s) and the average firing rate computed across the entire recording session. We added a small value (0.01 Hz) to the numerator for stability.

#### Classification of interneurons into two types

Interneurons were bimodal in their cache modulation scores and we grouped them into functional subtypes using a two-component Gaussian mixture model (Figure 1). To explore the physiological identity of these groups, we trained a linear discriminant classifier using single cell metrics as predictors (firing rate, spike width, spike asymmetry, CV2, autocorrelation rise time, and the spike derivative) and the mixture model clusters as the labels. We fit the classifier on 90% of the cells, and evaluated it on the remaining 10%. We also projected these held-out cells on the discriminant line for visualization (Fig. 1h). To obtain a projection score for each interneuron, we fit a classifier for ten distinct 90/10 splits of the population. Because of their physiological similarity to hippocampal interneurons in mammals, we refer to cache-suppressed interneurons as PV-like (narrow and asymmetric waveforms, high firing rates) and to cache-enhanced interneurons as SST-like (wide and symmetric waveforms, low firing rates).

#### Correlation functions

For Fig. 2h, we re-analyzed the preprocessed data of Chettih et al.^1^ and used their correlation function normalization. In brief, we formed population vectors for each cache, retrieval, or visit by taking the average normalized firing rates of all neurons around the event (from 250 ms before the start to 250 ms after the end of each cache or retrieval, and up to 500 ms on either side of arrival for visits) and subtracting each neuron’s mean activity across all events of the same type in that session. The correlation functions of Fig. 2h were then drawn by calculating the Pearson correlation between pairs of these population vectors as a function of the distance between their sites. For Fig. 2j, we drew from the excitatory cells of the publicly available Chettih et al.^1^ dataset and calculated the mean firing rates of 68 simultaneously recorded E cells from a single session. Fig. 2j shows the firing rates of these neurons during two cache-retrieval pairs.

#### Network model and mean-field theory

##### Network model

We simulated a recurrent network of three neuronal populations: an excitatory population (E) of 900 neurons and two inhibitory populations, SST and PV, of 225 neurons each. Each neuron was described by two variables: a synaptic current and a firing rate. We denote the synaptic current into neuron i in population *µ* by 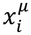, with *µ* ∈ {*E*, SST, PV}. The neuron’s firing rate was given by the rectified current 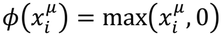. The currents evolved according to standard recurrent network dynamics

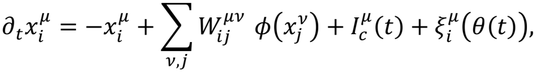

where time was measured in units of the membrane time constant. The three terms to the right of the leak were the recurrent input, a constant input 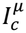 that was the same for every neuron of a population, and a spatially tuned input 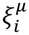 that depended on the position *θ*(*t*) of a simulated animal on a circular track.

The recurrent weights were chosen randomly. Each connection was drawn independently from a Gaussian distribution with a mean and variance that depended on the choice of pre- and post-synaptic cell type. We then applied the row normalization of Rajan and Abbott^10^, separately to each connection type, so that the weights that a neuron received from any one population summed to its mean, 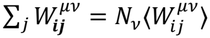with *N*_*ν*_ the number of presynaptic cells in population *ν* (SM Sec. 2). The SST population received no connections from the E or PV populations, and the PV population received none from the SST population (Fig. 2b). Following the tight-balance assumption of the SM, the SST → E and E → PV connections were chosen to be strong–see SM Table 1 for the parameter values.

**Table 1.**
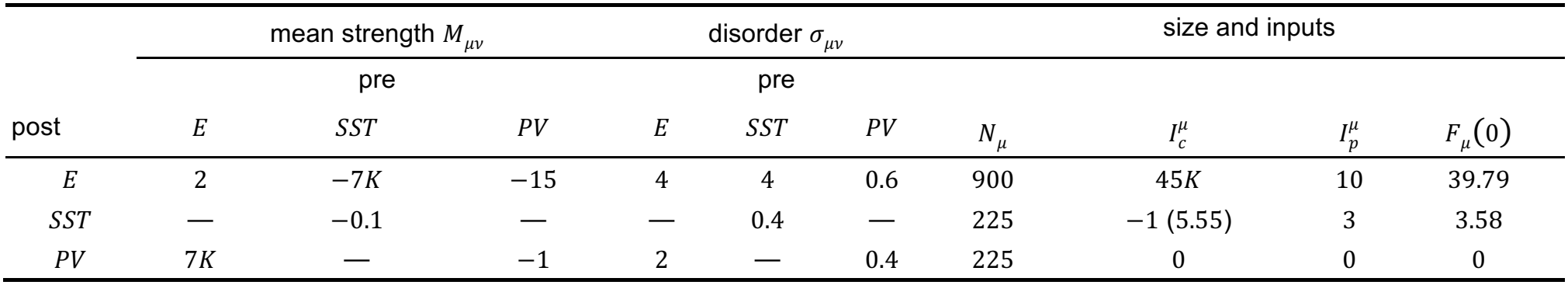
Parameters of the simulated network. Each row is one population. The first two blocks give the mean strength *M*_*µν*_ and the disorder *σ*_*µν*_ of the connections that the population received from each presynaptic population. A single weight had mean *M*_*µν*_/*N*_*ν*_ and variance 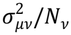, and a dash marks a connection that was absent from the model. The last block gives the number of neurons *N*_*µ*_, the constant input 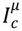 (in parentheses, its value during SST stimulation), the amplitude of the spatial input 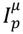 and its variance *F*_*µ*_(0). *K* is the E/I balance scale: it sets the strength of the strong connections onto and from the *E* population and of the constant input to *E*, and the balanced limit of the theory corresponds to *K* ≫ 1. We used *K* = 15.

|  | mean strength *M*<sub>*μν*</sub> |  |  | disorder *σ*<sub>*μν*</sub> |  |  | size and inputs |  |  |  |
|  | pre |  |  | pre |  |  |  |  |  |  |
| post | *E* | *SST* | *PV* | *E* | *SST* | *PV* | *N*<sub>*μ*</sub> | *I*<sub>*c*</sub><sup>*μ*</sup> | *I*<sub>*p*</sub><sup>*μ*</sup> | *F*<sub>*μ*</sub>(0) |
|---|---|---|---|---|---|---|---|---|---|---|
| *E* | 2 | −7*K* | −15 | 4 | 4 | 0.6 | 900 | 45*K* | 10 | 39.79 |
| *SST* | — | −0.1 | — | — | 0.4 | — | 225 | −1 (5.55) | 3 | 3.58 |
| *PV* | 7*K* | — | −1 | 2 | — | 0.4 | 225 | 0 | 0 | 0 |

The spatially tuned input gave each neuron its own random place preference. We first laid down *n*_*f*_ = 4050 box-shaped basis functions on the track, centered at evenly spaced angles *ψ*_*k*_; the *k*-th basis function was equal to one when the animal was within *w* = 1.25 rad of *ψ*_*k*_ and to zero otherwise. Each neuron then received a random linear combination of these boxes,

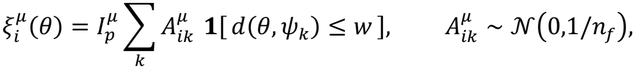

where *d* denotes distance along the circle and 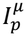 set the overall amplitude for population *µ*. Because the mixing weights 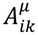 were Gaussian, this input was a Gaussian random function of position that was independent from neuron to neuron and had zero mean. Its covariance between two positions a distance *r* apart was the thresholded linear function *F*_*μ*_ (*r*) = *F*_*μ*_(0)max{1 − |*r*|/*l*, 0}, with range *l* = 2.5 rad and 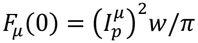. This was precisely the form of spatial input assumed in the theory (SM Secs. 1.1 and 2). The PV population received no spatially tuned input of its own 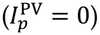 and inherited its tuning through the E → PV connections.

A realization of the network was therefore fixed by three random draws: the recurrent weights, the mixing weights *A*, and the initial currents *x*(0), which were drawn independently from a standard normal distribution. The figure shows a single realization. All parameter values are listed in SM Table 1.

#### Simulation protocol

The equations were integrated with a fixed-step fourth-order Runge–Kutta scheme with a time step of Δ*t* = 0.0233. The spatially tuned input was precomputed at 4050 evenly spaced positions on the track and, at every stage of each step, read off at the grid point nearest to the animal’s current position. The simulated animal alternated between running laps around the track (500 time units per lap) and standing still (five stops of 100 time units each). SST stimulation was delivered during the final four stops. In a stimulated stop, the constant input to the SST population, 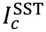, was raised from its baseline value of −1 to 5.55 for the interval from 15 to 85 time units after the animal stopped, and was returned to baseline afterwards.

For display purposes, we subsampled the network down to 100 representative cells in Fig. 2d. We first discarded cells that were active on fewer than 5% of the recorded samples. For each remaining cell we computed a tuning curve, defined as its mean firing rate in each of 64 equal position bins over the samples at which the animal was running. The cells were sorted by the position of the peak of this curve, and 100 of them were chosen so that their peak positions tiled the track as evenly as possible. Each cell’s rate was then divided by its own baseline, defined as its mean rate over the running samples. To prevent nearly silent cells from producing extreme ratios, baselines smaller than the 10th percentile of the baselines of the retained cells were set to that percentile. The grey scale runs from zero (white) to six times the baseline (black).

The strips in Fig. 2i are taken from this raster during the four stimulated stops. Each strip shows the last sample of the stimulated interval of one stop. The blue region beside each pair of strips indicates which cells have place fields near the position of the stop. Its width corresponded to the spatial correlation function of the effective single-population model without recurrence (*σ*_eff_ = 0), at the effective net input and effective spatial input of the simulated network during SST stimulation, solved in the balanced limit. We normalized this function as in Fig. 2f-g, set negative values to zero, and evaluated it at the distance between the location of the agent and the peak of that cell’s tuning curve.

#### Mean-field correlation functions

In Figs. 2c, f and g, we show the phase diagram and correlation functions as described by the mean-field theory given in the SM. These results describe the limiting behavior of the network at large network sizes. As we show in the SM, the fixed-point equations for the E cells in the three-population network reduce to those of a single inhibitory population. This allows us to draw a phase diagram for the dynamical regime of the network in terms of two effective parameters: the effective recurrence 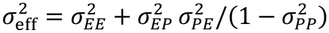 and the effective net input 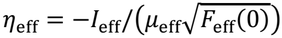, where

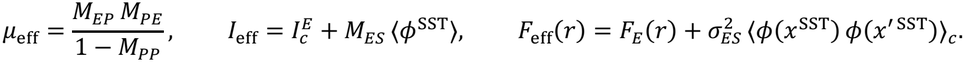

Here *µ*_eff_ is the effective mean coupling of the E population, *I*_eff_ is the net constant input to the E population, and ⟨*ϕ*^SST^⟩ is the mean firing rate of the SST population. In addition, we have defined the scaled mean connection strength 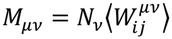, and variance 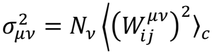, where ⟨·⟩_*c*_ denotes the cumulant. Note that *µ*_eff_ is negative owing to the strong disynaptic inhibition provided by the recurrent E-PV connections. *F*_eff_(*r*) is the effective covariance of the spatial input to the E population. Its last term is the covariance of the firing rate of an SST neuron at two positions a distance *r* apart. The PV population contributes no term to *F*_eff_ because it received no spatially tuned input.

The transition line marks the parameter values at which the network switches between the fixed-point state and the chaotic state. It is given by the condition 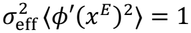, where the average is taken over the distribution of excitatory currents at the fixed point (SM Secs. 1.3 and 2.3). The four labeled points correspond to the correlation functions shown in panels f and g. Within each pair of points, the downward displacement in *η*_eff_ represents an increase in SST inhibition, which we implemented by lowering the net constant input to the E population, *I*_eff_, while holding the other effective parameters fixed. The four points used the parameters of SM Table 1 with the following changes. For the high-recurrence pair, *σ*_*EE*_ was raised to 8.90, giving *σ*_eff_ = 9; for the low-recurrence pair, every *σ*_*μν*_ was multiplied by 0.025 and *σ*_*EE*_ was then set to 1.5, giving *σ*_eff_ = 1.5. In each pair, *I*_eff_ was then set so that *η*_eff_ = 0.0187 (low inhibition) or *η*_eff_ = 0.004 (high inhibition), with *F*_eff_(*r*) computed at the baseline SST input and held fixed. This gave *F*_eff_(0) = 49.18 for the high-recurrence pair and *F*_eff_(0) = 39.79 for the low-recurrence pair. The SST firing-rate covariance that enters *F*_eff_(*r*) was computed from the single-population theory of the SM.

Fig. 2f-g show the spatial correlation function of the excitatory firing rates at these four points. The correlation between the rates of a neuron at two positions a distance *r* apart is 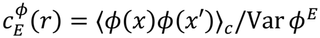, where *x* and *x*′ denote the currents into the neuron at the two positions (SM). Following Chettih et al.^1^, we subtracted the mean of each neuron across all locations in space before computing correlations: 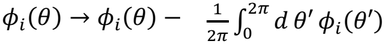. Intuitively this corresponds to the practice of subtracting the mean activity of a neuron across all caches/retrievals/checks/visits before computing correlation functions^1^. In the mean-field theory, this is equivalent to subtracting from the correlation function its mean over all distances, 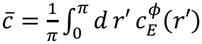, and rescaling by the reduced variance, 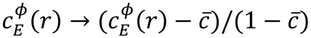.

We obtained the curves in Fig. 2f-g by solving the mean-field equations of the effective single-population theory (SM Sec. 2.3), in which the E population is described by the effective parameters defined above. The four states were solved in the balanced limit of the theory (SM; *K* ≫ 1). For the chaotic state, the mean and variance of the excitatory currents were taken from the time-dependent equations (SM Sec. 1.2) of the effective single-population model, and the spatial correlation function was taken to be the smallest root of SM Eq. 14 at each distance. The curves in Extended Data Fig. 2b were obtained in the same way for the network with connections from E to SST cells, except that the SST population can no longer be solved separately, so we solved the mean-field equations of the three populations jointly at the parameters of the simulated network (*K* = 15).

#### Dependence on network size

Panel e shows how sharply the rate correlation function falls at zero distance, measured by the slope 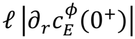, as a function of the number of neurons *N*. The open markers are simulated networks and the lines are theory. The simulated networks were single-population networks of the effective single-population model (SM Sec. 2.3), with mean coupling *µ*_eff_ = −787.5, disorder *σ*_eff_ and input variance *F*_eff_(0) (as for the corresponding pairs above), and with *N* = 900, 1800, 3600, 7200 and 14400 neurons. The high-recurrence networks had *σ*_eff_ = 9 and were placed exactly on the critical line, at *η*_eff_ = 0.00485; we drew 64, 64, 48, 48 and 32 networks at the five sizes. The low-recurrence networks had *σ*_eff_ = 1 and the same *η*_eff_, with 32 networks at each size. In both cases the constant input was set from the finite-*µ* equation for *h*, so that the mean-field value of *h* was exactly that of the intended state.

Each network was simulated at a single position, where the input to each neuron was the constant input plus an independent Gaussian variable of variance *F*_eff_(0). We integrated the dynamics to a fixed point *x*^∗^ with the forward Euler method, stopping when the largest rate of change of any current fell below 10^−9^; networks that had not converged after 6000 time units were excluded (3, 3, 3, 5 and 4 of the high-recurrence networks at the five sizes, and none of the low-recurrence networks). Rather than estimating the slope from two nearby positions, we computed it exactly from the linear response of the fixed point. With *D* = dia*g*(*ϕ*′(*x*^∗^)) and *P* the projection that removes the population mean,

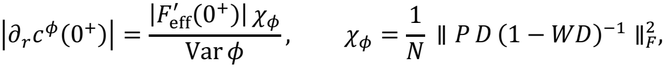

where Var *ϕ* is the variance of the rates across the neurons of the network.

For the low-recurrence networks the markers show the mean across networks and its standard error, and the line is the mean-field value 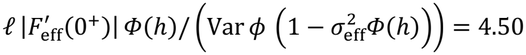. For the high-recurrence networks the distribution across networks is heavy-tailed, so the markers show the median and its bootstrap standard error (2000 resamples). The mean-field slope diverges on the critical line, and the line in the panel is a power law *aN*^1/2^ whose prefactor *a* alone was fitted to the medians by least squares on logarithmic axes.

#### Out-of-field barcode activity

In Extended Data Fig. 2c-d, we show that increasing the strength of the spatial inputs into the SST population increases the degree of out of field activity in the high inhibition mode. To show this, we wanted to change the strength of the spatial input to the SST cells without changing anything else about the state of the network. We therefore multiplied the variance of the SST spatial input, *F*_*S*_(0), by a factor between 0 and 1.67, and for each factor we re-solved three parameters of the *E* population: the variance of its own spatial input *F*_*E*_(0), its constant input 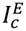, and the mean SST-to-*E* coupling *M*_*ES*_. These were chosen so that the mean-field description of the *E* cells (their effective coupling strength 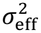, their effective net input *η*_eff_ in both inhibition states, and their total effective spatial input during stimulation *F*_eff_(0)) stayed equal to that of the simulated network in Fig. 2d (SM Table 1). A factor of 0 gives SST cells with no spatial tuning, a factor of 1 gives the network of Fig. 2d (*F*_*S*_(0) = 3.98), and the largest factor (*F*_*S*_(0) =5.96) is the point at which the *E* cells receive no direct spatial input, so that all of their tuning arrives through the SST cells. We simulated eight factors, with six independently drawn networks for each; these networks were eight times larger than that of Fig. 2d (7200 *E* cells), with all coupling parameters unchanged. Extended Data Fig. 2c shows the stimulated stops at 180° and 240° for the networks with factors 0 and 1, simulated at the size of Fig. 2d and displayed as in Fig. 2i.

Each simulation compared the two inhibition states of the same network at the same position. The simulated animal ran to four positions in turn (90°, 180°, 270° and 360°) and stood still at each. At each position the network was first held at the baseline SST drive, the low-inhibition state, for 2100 time units, of which the first 100 were discarded and the remaining 2000 were used to compute each cell’s time-averaged firing rate. The averaging is needed because the low-inhibition state is chaotic, so a cell’s rate fluctuates around a mean that depends on the cell and the position. The constant input to the SST cells was then raised from −1 to 5.55, the high-inhibition state, in which the network settles to a steady state. We discarded 100 time units and averaged the rates over the next 35. The equations were integrated with a fourth-order Runge–Kutta method with a step of 0.023 time units.

We then asked how much of the high-inhibition activity is carried by cells that were not in a place field beforehand. At a given location in space, a cell was called in-field if the cell’s time-averaged low-inhibition rate at that position was at least as high as the mean plus one standard deviation of this rate across all locations and cells and was called out-of-field otherwise. The out-of-field share is the summed high-inhibition rate of the out-of-field pairs divided by the summed high-inhibition rate of all pairs, as described in the SM. We computed one value for each network, pooling its four positions, and report the mean and standard error across the six networks. We additionally compared this to the theoretical prediction described in the SM, which we evaluated by solving the three-population mean-field equations for each of the two states.

For the data in Extended Data Fig. 2e, we averaged the normalized rate of each E cell over the last 500 ms of each visit or cache, and pooled all cells and events. For the model, we solved the three-population mean-field equations with *F*_*S*_(0) = 5, averaged the visit rates over the same 500 ms (25 time constants), and normalized both states by the mean and standard deviation of the visit-state rate.

### Connectivity analysis

Monosynaptic connections are detectable in electrophysiological data as a fast, reliable spike timing relationship between two neurons^11,12^. This relationship manifests as a sharp peak (excitatory) or dip (inhibitory) asymmetrically offset from *δ* = 0 in the cross-correlogram C:

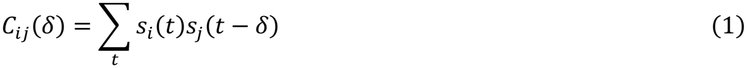

where *δ* is the time lag, and *s*_*i*_, *s*_*j*_ are the spike trains of reference and target neurons *i, j*, binned at 0.1 ms, such that each bin is either 0 or 1. In this case, *C*_*ij*_ reflects the spike count of the target neuron conditioned on the reference neuron emitting a spike.

To quantify the connectivity of E, PV-like and SST-like cells, we detected putative monosynaptic connections in long-duration recordings (sleep dataset, see above) using a two-step approach. First, we trained a convolutional neural network^13^ to assign each *C*_*ij*_ a value between 0 and 1, reflecting the probability of a connection, and retained *C*_*ij*_ whose values exceeded a threshold of 0.2. This approach allowed us to prune the data from 3510712 pairs of neurons down to 527503, massively reducing the computational overhead of the next step. We fit each retained *C*_*ij*_ with a parametric model to quantify its synaptic component^14^. The parameters of this model corresponded to the synaptic onset and timescale, which could take on unrealistic values in falsely detected pairs. We therefore imposed additional thresholds on these parameters (see below), which resulted in a final set of connections for analysis.

#### Neural network

Here, we followed the approach laid out by Fink et al.^13^. We computed CCGs with a binsize of 0.1 ms, and interpolated over bins at ±0.3 ms lags to correct for sorting artifacts. We deconvolved the autocorrelograms of neurons *i, j* from *C*_*ij*_ to remove fast components due to spike bursts, and median-filtered *C*_*ij*_ with a 25ms window to obtain its slow, baseline component^15,16^. Finally, we normalized *C*_*ij*_ by subtracting its baseline and dividing by the standard deviation computed at lags outside ±10 ms. This was done to facilitate deep-network labeling.

Normalized *C*_*ij*_ served as input to a neural network made up of two convolutional layers (channels: 16, kernel: 9, stride: 3 and 1) and three fully connected layers (512, 256, and 128 units), each followed by a ReLU. The output was a single sigmoidal unit producing values between 0 and 1.

We defined separate networks for detecting excitatory and inhibitory connections. To train each, we manually curated *C*_*ij*_ with significant deviation around the zero lag to obtain a set of n=2000 inhibitory and excitatory connection examples.

We allocated 70% of positive examples for training and 30% for validation and testing (15% each). We optimized the network using Adam with a binary cross-entropy loss at a learning rate of 1e-5 and weight decay of 0.01 (L2 term added to gradients). For the purpose of training, unlabeled pairs were treated as negative examples, and we sampled 2000 of them randomly on each epoch of training. We trained the network for 200k epochs, evaluated it on the validation set every 5k epochs, and retained the network with the lowest validation loss.

We used these networks to score every *C*_*ij*_ in the dataset.

#### Parametric models of connections

We fit each *C*_*ij*_ that received a network score >0.2 with a parametric model to isolate its synaptic component and quantify the strength of synaptic transmission. In particular, we treated *C*_*ij*_(*δ*) as *N*_*i*_ observations (number of reference spikes) from a binomial process^14^ with probability *p*_*δ*_:

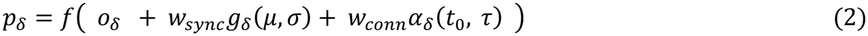

where *f* was a logistic function, *o*_*δ*_ a fixed offset term (i.e., the median-filtered baseline), and *w*_*sync*_, *w*_*conn*_ parameters of two rapid components in *C*_*ij*_. *g*_*δ*_ was a symmetric Gaussian to account for fast, common input around *δ* = 0 :

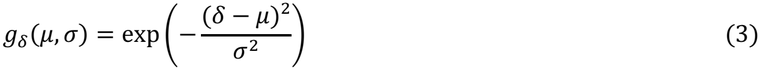

where *µ, σ* were the mean and standard deviation. *α*_*δ*_ was an asymmetric term to account for the fast synaptic component:

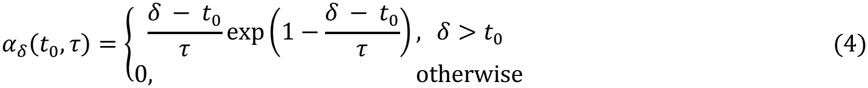

where *t*_0_ and *τ* were the onset and timescale of a decaying exponential.

*C*_*ij*_ that were assigned scores >0.2 by the inhibitory neural network often exhibited a sharp, symmetric peak around zero, presumably reflecting rapid, shared input. This motivated the *g*_*δ*_ term in the model to prevent

*α*_*δ*_ from capturing shared synchrony. In contrast, the zero-centered peak was absent among *C*_*ij*_ detected by the excitatory neural network, so in this case, we fixed *w*_*sync*_ = 0 to simplify model fitting.

We fit these models in two alternating phases. First, {*µ, σ, t*_0_, *τ*} were updated using approximate gradient descent with {*w*_*sync*_, *w*_*conn*_} fixed, and then the reverse using analytical gradients. Because this model does not have a unique solution, we fit each *C*_*ij*_ 10 times with unique initial parameters, and picked the model with the greatest log likelihood.

Finally, we implemented an exclusion criterion based on the fitted parameters of the synaptic component, *α*. True connections have strictly positive delays *t*_0_ and *τ* on the order of milliseconds. Visualizing all putative connections as a scatter of these parameters revealed a distinct density, in agreement with these physiological constraints. To exclude outliers from the analysis, we fit a 2D Gaussian to this density, and retained pairs with a high likelihood under the model and *t*_0_ > 0.2 ms. These pairs were used for all subsequent analyses (n=10975 excitatory and n=18637 inhibitory connections).

#### Transmission strength

We calculated the monosynaptic transmission strength *t* by defining the increase (or decrease) in the postsynaptic cell’s probability of firing over its baseline:

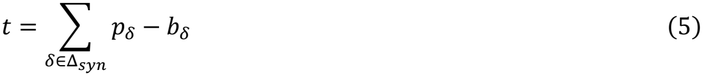

where *b*_*δ*_ = *f*(*o*_*δ*_) was the baseline, and Δ_*syn*_ the support of the synaptic term *α*. This metric measures the expected number of added (or subtracted) postsynaptic spikes per presynaptic spike^11^. *t* was positive in excitatory connections, but negative in the case of inhibitory connections. In Figure 3, we report the distributions over *abs*(*t*) to represent stronger connections as larger absolute values. For comparing inhibition of E and I cells (Fig. 3b, right), we instead measured transmission strength as a fractional change relative to baseline to account for large differences in postsynaptic firing rate^17^:

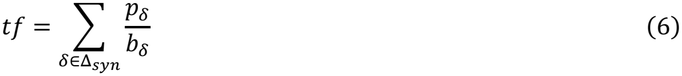

This was done to account for the fact that inhibitory cells had vastly higher baseline rates, which artificially inflates the *t* metric above.

#### Average transmission strength

We measured mean transmission strength of a population as a weighted sum over the pool of detectable connections:

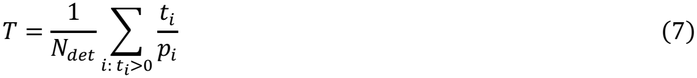

where *p*_*i*_ was the probability of detecting pair *i* of strength *p*_*i*_, and *N*_*det*_ the number of pairs where connections were detectable. This corresponded to an inverse probability weighted average to correct for biases in the frequency of different transmission strengths in our dataset. In other words, if the probability of detecting a given connection were 0.25, it ought to be counted 4 times. With enough data, this approach provably converges to the correct distribution over detectable transmission strengths. We estimated *p*_*i*_ as the fraction of 1000 samples drawn from the pair’s *p*_*δ*_ model to which the neural network assigned a score >0.2. Finally, *N*_*det*_ was estimated by injecting a range of transmission strengths observed in our data to the baseline model *b*_*δ*_ associated with each pair. If at least one injected transmission strength was assigned >0.2 by the neural network in over 50% of the 1000 samples, this pair was deemed detectable. We performed this procedure in every pair of neurons to estimate *N*_*det*_.

We then computed *T*_*E*→*PV*_⁄*T*_*E*→*SST*_ to compare excitatory transmission onto PV and SST cells, and *T*_*SST*→*E*_⁄*T*_*PV*→*E*_ to compare inhibitory transmission from SST and PV cells onto E cells. Finally, we measured the relative inhibitory to excitatory transmission strength as *IE* = *T*_*I*→*E*_⁄*T*_*E*→*I*_, and reported *IE*_*SST*_⁄*IE*_*PV*_ to compare the inhibition-to-excitation ratio of SST cells with that of PV cells.

### Cache-pattern reactivation

Here we describe the cache-pattern reactivation analysis of Fig. 4. Spike counts were binned at 60 Hz (the camera frame rate), and normalized as described in the original study: each unit’s spike count was divided by its standard deviation across the session, regularized by 0.6 Hz, and a centered 30-min moving average was then subtracted. We included units with a contamination rate below 1 and a mean rate above 0.02 Hz. For each cache, we defined a reference vector by calculating the mean normalized rate of every E and PV cell from 250 ms before cache onset (or from departure from the previous perch, if later) to 250 ms after cache offset. For caches longer than 2 s, we used only the first and last second of the cache and these margins, as in Chettih et al.^1^ To remove non-site-specific cache modulation, we additionally subtracted the mean reference vector across all caches in the session. For each retrieval, check, and visit we then calculated population vectors by computing the normalized rate of every E/PV cell in a window from 2 s before to 4.67 s after event onset, and averaged it in 100 ms bins with a stride of one frame (16.7 ms); events whose window extended beyond the recording were excluded. As with the cache reference vectors, we similarly subtracted out the mean component for each retrieval/check/visit in each time bin and for each neuron. We additionally computed the population SST rate for each event, normalized as above and averaged in the same 100 ms sliding bins.

We evaluated the relative timing of SST activation and the reactivation of the reference vector across each event type. Reactivation at time bin *t* was computed for each event as the cosine similarity between the retrieval/check/visit population vector at time *t* and the cache reference vector. (Note we used cosine similarity rather than Pearson correlation to avoid subtracting off trial-by-trial fluctuations in the overall population rate, which may cofluctuate with SST activity.) We ran this analysis for all cache-event pairs occurring at the same site, and to control for non-site-specific effects, we reran this analysis pairing caches at one site with retrievals/checks/visits at an adjacent site ∼5 cm apart. To account for slow population level fluctuations, we additionally excluded cache-event pairs that occurred less than 5 min apart.

We included all sessions with at least 2 SST cells and at least 10 E or PV cells (42/54 sessions included). Within each session, reactivation traces were averaged over pairs, and the session means were then averaged to produce the plots in Fig. 4a. Error bands are the standard deviation of this mean over 1,000 bootstrap resamples of sessions, drawn with replacement.

#### Reactivation kernel analysis

To analyze the trial-by-trial relationship between SST activity and the cosine reactivation statistic computed above, we additionally carried out a linear time invariant (LTI) analysis. Both signals were recomputed on a one-frame grid (16.7 ms bins, no overlap) using the same cells, pairs, centring, and sessions as above, with same-site pairs only. To compare across sessions and event types, the SST and reactivation traces of each session and event type were each z-scored by a single mean and standard deviation taken over all of that session’s pairs and time samples. A session contributed a kernel for an event type if it had at least 5 events of that type. Kernels were averaged across sessions with equal weight, and error bands are the standard deviation over 1,000 session bootstrap resamples.

We fit, by least squares pooled over all pairs within a session:

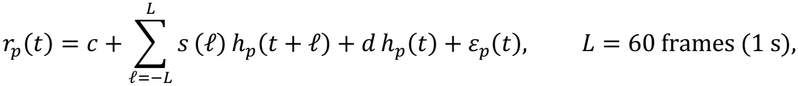

where *r*_*p*_ and *h*_*p*_ are the z-scored reactivation and SST traces of pair *p, s* is the kernel drawn in Fig. 4b, *c* is an intercept, and *d* is a nuisance coefficient at zero lag. The nuisance term absorbs coupling faster than one frame, which can arise from spike-sorting errors. With this convention, kernels with most of their weight on negative lags imply that SST activity precedes the reactivation. To examine the relative timing of these two signals within sessions, we additionally computed the location of the peak lag for the kernel of each session (Fig. 4c).

Given that we compute these kernels with spiking data binned in 16.7 ms frames, we additionally included a smoothness (second derivative) penalty to the least squares objective:

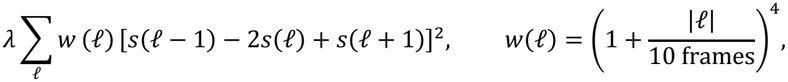

so that the kernel keeps one-frame resolution near zero lag and is smoothed progressively more at long lags, where only slow structure is expected. The weight is symmetric in time, so the penalty cannot create a lead or a lag. The penalty strength was set by leave-one-session-out cross-validation of the pooled fit summed over the three event types, over a grid of 10^*j*/4^, and we scaled the penalty by the number of rows, so that sessions with fewer events were not smoothed more aggressively. The selected penalty was 10^−1/2^ per row. The units of the kernel in Fig. 4b are the above per-frame regression coefficients *s*(*l*), multiplied by the frame rate. That is, they reflect the extent to which a one standard deviation increase in the SST activity changes the reactivation metric in units of standard-deviation, per second of SST input.

For Extended Data Fig. 5a–c, we repeated this analysis using only reactivation samples from 2 s before to 250 ms after event onset, with the same penalty. SST activity up to 1 s later still entered through the lagged terms.

#### Occupied vs. empty check analysis

A check was labelled “occupied” if the checked site held at least one seed at the time of the check and “empty” otherwise. Occupied checks are rare (5% of all checks), so the split was restricted to those of the above sessions with at least 20 occupied checks (27/54 sessions). The reactivation and SST traces were computed exactly as for Figure 4a. As there, the per-bin mean subtraction of the population vectors described above was done across all checks, before splitting checks into occupied and empty. Given the small number of occupied checks, subtracting the mean of the occupied checks from each event would subtract most of the signal of interest.

## AI use statement

We used Claude (Anthropic; models Opus 5-5.5, Fable 5-5.2) to assist with coding analyses and simulations. Parts of the Supplementary Methods were drafted with assistance from Claude, based on our own code and mathematical derivations.

## SUPPLEMENTARY MATERIAL

Here we derive the analytical results presented in the main text. We proceed in two steps. First, in Sec. 1, we consider a simple model consisting of a single inhibitory population. We show that in this model, spatial correlation functions become sharp around the transition to chaos. Then, in Sec. 2, we show how one can generalize these results to the three population model considered in the main text. In this way, we show that the two effective parameters, *η*_eff_, *σ*_eff_ control the critical behavior and spatial sharpening of the three population model.

## 1 Single population model

### 1.1 Setup

Consider a recurrent neural network consisting of *N* neurons [1]. The synaptic currents, or preactivations, of each neuron are denoted by *x*_*i*_ with 1 ≤ *i* ≤ *N*. Each neuron receives recurrent inputs from the rest of the network together with spatial inputs, *I*_*i*_(*θ*), where *θ* is the location in space (e.g. the angle on the circular track example of Fig. 2). The dynamical equations are

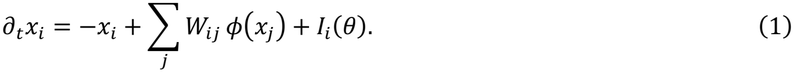

The nonlinear function *ϕ*(·) maps the preactivations to a set of firing rates. In what follows, we take *ϕ*(*x*) = ReLU(*x*). Note that in everything that follows we measure time in units of the membrane time constant *τ*_*m*_ ≈ 20 ms.

The spatial inputs to each neuron *I*_*i*_(*θ*) are drawn iid from a Gaussian process with a mean *I*_*c*_= ⟨*I*(*θ*)⟩, and a spatial covariance function *F*(*θ* − *θ*′) = ⟨*I*(*θ*)*I*(*θ*′)⟩_*c*_ where we use ⟨·⟩_*c*_ to denote cumulants. In what follows we assume that the timescale over which the spatial position changes is much slower than the timescale of neuronal fluctuations.

The matrix *W*_*ij*_ is a random matrix with a mean ⟨*W*_*ij*_⟩ = *µ*/*N* and variance 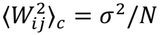. Following Rajan and Abbott [2], we enforce a row normalization condition to reduce the total level of neuronal heterogeneity. Concretely, given an iid random matrix *J*_*ij*_ with zero mean and a matching variance, 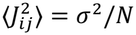, we set

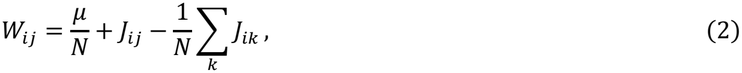

so that the dynamics may be written as

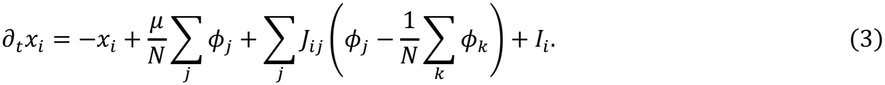

In what follows, we focus on the tightly balanced limit, 1 ≪ |*µ*|, *I*_*c*_ ≪ *N* to simplify the analysis [3, 4]. While we draw the connections from a Gaussian distribution in the simulations of the main text, we expect that our results hold for non-heavy-tailed distributions, such as random graph models [3].

### 1.2 Mean-field equations

Let us define the empirical mean and autocovariance as:

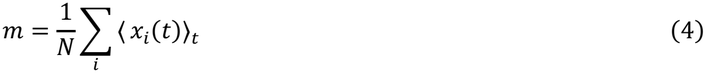

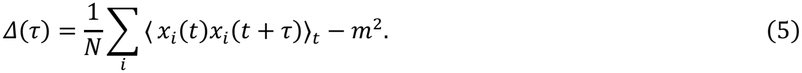

These quantities are self averaging in the large *N* limit and can be calculated through mean-field theory. The mean-field theory for this network without spatial inputs *I*_*i*_(*θ*) or the normalization Eq. (2) was described in Ref. [3], and we follow their presentation here.

The first step is to consider an idealized unit *x* and replace its recurrent inputs with a draw from a Gaussian process, *η*. The dynamics of *x* are given by

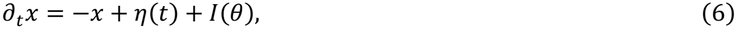

where *I*(*θ*) is a draw from the same distribution as the inputs, and the statistics of *η* obey the self-consistency conditions:

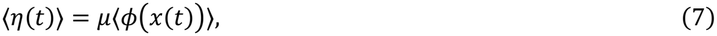

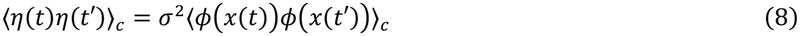

where the average is over both the input *I* and the stochastic process *η*. Note that had we not imposed the row normalization condition Eq. (2), the autocorrelation of *η* would be fixed by the second moment of *ϕ* rather than its second cumulant, ⟨*η*(*t*)*η*(*t*′)⟩_*c*_ = *σ*^2^⟨*ϕ*(*x*(*t*))*ϕ*(*x*(*t*′))⟩, as in Ref. [3].

Averaging over both sides of Eq. (6) gives the equation for the mean *m* = ⟨*x*⟩:

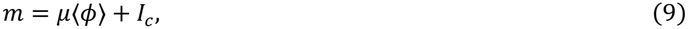

as well as the autocovariance function, ⟨*x*(*t*)*x*(*t*′)⟩_*c*_ = Δ(*t* − *t*′), which we assume is translation invariant:

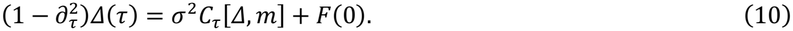

Above we have used the assumption that the spatial location changes much more slowly than the timescale of neuronal fluctuations, and we have defined the functional *C*_*τ*_[·,·] mapping preactivation covariances onto postactivation covariances at a time lag *τ*:

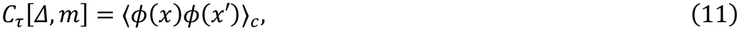

with averages over *x, x*′ taken over the following normal distribution

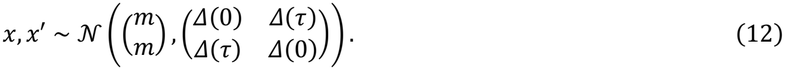

The above equations may be solved self-consistently to obtain the dynamical behavior of the system *given a fixed set of spatial inputs*.

We now consider the correlations between activity patterns at two different locations in space, *θ* and *θ*′. We assume that the spatial inputs vary more slowly than the neuronal fluctuations. Thus, the spatial correlations can be treated by considering two independently initialized copies of the same network–i.e. two networks with the same draws of *W*_*ij*_ and *I*_*i*_(*θ*). One copy receives inputs *I*_*i*_(*θ*) and the other *I*_*i*_(*θ*′). Denoting the activity patterns of these two copies by *x*_*i*_(*t, θ*) and *x*_*i*_′(*t, θ*′), we define the *empirical spatial correlation function*:

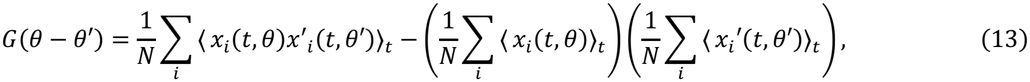

where the average is over time.^1^

In analogy to the temporal autocorrelation function, the spatial correlation function is self-averaging and satisfies the equation

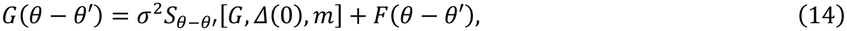

where the functional *S*_*θ*−*θ*′_[·,·,·] maps preactivation spatial correlations onto postactivation correlations:

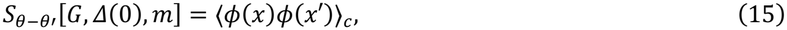

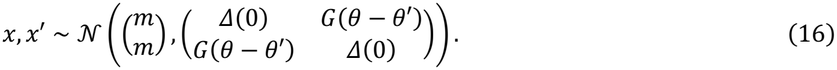

from which it follows that *G*(0) = lim_*τ*→∞_Δ(*τ*). Numerically, one first solves the Eqs. (9) and (10) for *m*, Δ(*τ*) and then uses these parameters to obtain a solution for *G*.

### 1.3 Fixed points and divergence of spatial correlations

We now show that the critical behavior of this system is controlled by two effective parameters. To do this, we specialize to the fixed point regime, *∂*_*τ*_Δ(*τ*) = 0 and analyze the stability of the resulting equations.

Defining the normalized baseline current 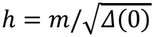 the mean-field equations can be reduced to a single equation for *h*:

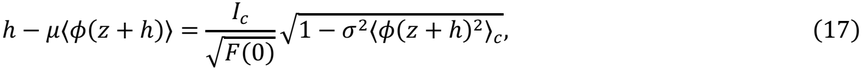

where now the average is taken over a standard normal variable *z* ∼ *N*(0,1), and we have used the assumption *ϕ*(*x*) = ReLU(*x*). Dividing by −*µ* and taking the balanced limit −*µ, I*_*c*_ ≫ 1 with −*µ*/*I*_*c*_= *O*(1) then gives the equation for *h*:

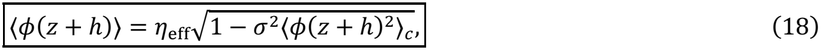

where we have defined the effective input:

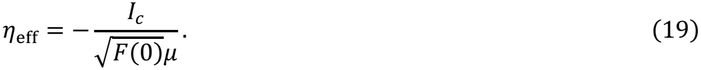

Clearly, Eq. (18) only depends on the two parameters 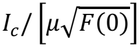 and *σ*^2^.

Linearizing the dynamical equations around a fixed point, the transition to chaos occurs when

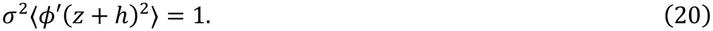

Since *h* is completely determined by *η*_eff_ and *σ*, it follows that these two parameters determine the critical behavior of the system.

We now show that around the transition to chaos, the spatial correlation function becomes infinitely steep near 0-distance. To do this, we first define the normalized spatial correlation function

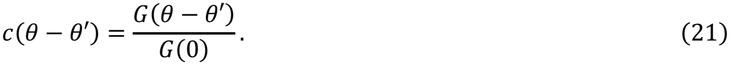

We now divide Eq. (14) by *G*(0) and expand in the limit |*c*(*θ* − *θ*′) − *c*(0)| ≪ 1. Applying Price’s theorem gives to leading order in 1 − *c*(*θ* − *θ*′)

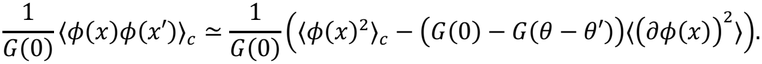

Note that the two-point term involving *∂ϕ* is a moment, not a cumulant. Inserting this expansion into Eq. (14) and rearranging gives

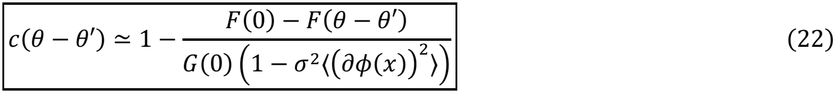

The condition for the transition to chaos is precisely 1 = *σ*^2^⟨(*∂ϕ*)^2^⟩. From Eq. (22), it follows that the local slope diverges for the thresholded linear *F* used in the main text. The spatial correlation function of the firing rates,

*S*_*θ*−*θ*′_/⟨*ϕ*(*x*)^2^⟩_*c*_, sharpens in the same way, since it depends on the position only through a differentiable function of *G*(*θ* − *θ*′).

### 1.4 Relaxation timescale

Here we show that at the transition to chaos, the relaxation timescale of the system goes as 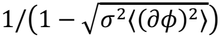. That is, on the critical line, the time it takes for the network to relax to a fixed point diverges. For the near-critical example shown in the main text Fig. 2d, we thus stay slightly off the critical line, so that the relaxation timescale of the system to the fixed point remains under 10 membrane timeconstants (i.e. around 200 ms), which is in line with the timescale of barcode reactivation as reported in Ref. [5].

To see this, we note that the slowest relaxation timescale of the system is set by the pole of the linear response function closest to the real axis [6]. As shown in Ref. [7] the response function is given by **R**(*ω*) = (**I** − **ΣW**)^−1^**Σ**, with **Σ**(*ω*) the diagonal matrix of single-cell responses, *Σ*_*ij*_(*ω*) = *δ*_*ij*_ *∂ϕ*(*x*_*i*_)/(1 + *iω*). Using standard random matrix theory results [2], we can see that the slowest relaxation timescale is given by 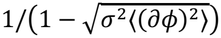.

## 2 Three population model

We now consider a random recurrent network consisting of multiple populations. In what follows, we use Greek indices to denote populations *µ, ν* ∈ {*E, S, P*}, and Roman indices for neurons. The dynamical equations are now

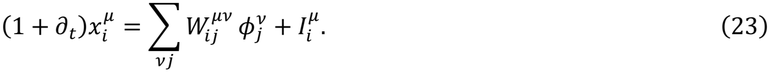

The connectivity matrix in this model is defined as

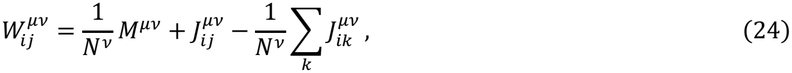

where *N*^*ν*^ is the number of neurons in population *ν* and the 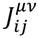 are zero-mean random variables that are i.i.d. for a given choice of connection type *µ, ν*. In this model, each (*µ, ν*) connection type therefore has its own mean and variance: 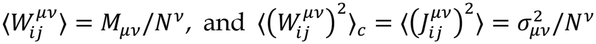. The inputs *I*_*i*_^*μ*^ may additionally have different means and spatial correlations for each population: 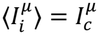 and 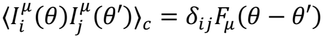. In other words each edge in Fig. 2b has a first and second moment associated with it.

We now make several simplifying assumptions on the distribution of connection strengths. We consider the limiting case in which:

1. The connections from *E* to *P* and *S* to *E* are much stronger than the other connection types.
2. The constant feedforward current into the *E* population is strong.
3. *S* receives vanishingly weak feedback connections from *E* and is not connected to *P*. Additionally we assume that the *S* to *S* connections are not strong enough to generate chaos.

Formally we assume that −*M*_*ES*_, *I*_*E*_, *M*_*PE*_ ∼ *K* with

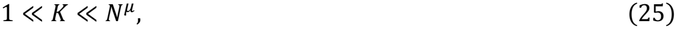

for all *µ*. Finally, we assume that *σ*_*SS*_, *σ*_*PP*_ < 1. This ensures that the dynamics of the *S* population are not chaotic and those of the *P* population are stable as shown below. All other non-zero parameters are taken to be order 1.

We now develop the mean-field theory for this system. Let us define the means and temporal autocorrelations for each population as:

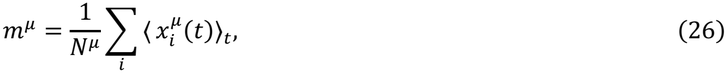

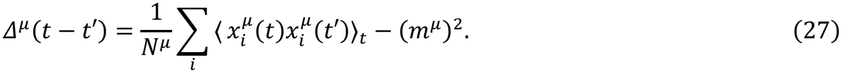

The mean field equations are

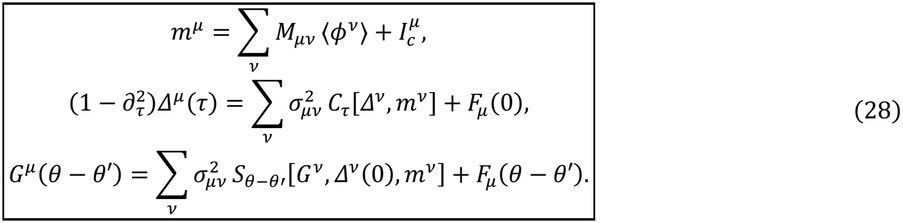

where the post-activation functionals *C*_*τ*_[·,·], *S*[·,·,·] are defined as in Eqs. (11) and (16), and *G*^*μ*^(0) = lim_*τ*→∞_Δ^*μ*^(*τ*). Note that we have again used the assumption that the spatial position changes much more slowly than any chaotic neuronal fluctuations.

### 2.1 Mean rates

We begin by considering the equations for the means. We insert the ansatz that the *P* cells sit far above their firing threshold, so that for a typical unit 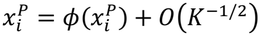. Formally:

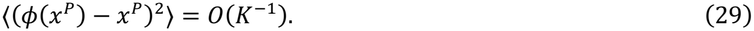

We additionally assume that ⟨*ϕ*^*E*^⟩, ⟨*ϕ*^*S*^⟩ ∼ 1, and ⟨*ϕ*^*P*^⟩ ∼ *K*. These assumptions will be verified self-consistently at the end of the calculation. In this limit, the leading order terms for the equation of *m*^*P*^, *m*^*E*^ give

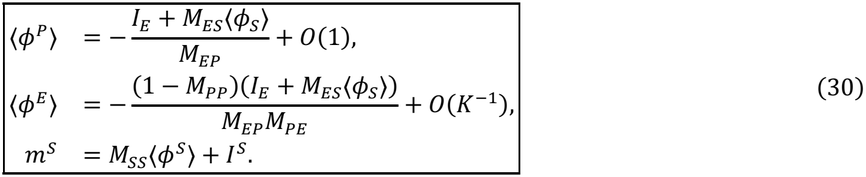

Note that the quantity *I*_*E*_ + *M*_*ES*_⟨*ϕ*_*S*_⟩ appearing in the first two equations is simply the mean feedforward current onto the *E* population. In the simplified setting in which *σ*_*SS*_, *M*_*SS*_ = 0, one has that the mean rate is given by the simple Gaussian integral: ⟨*ϕ*_*S*_⟩ = ⟨*ϕ*(*x*)⟩ with *x* ∼ *N*(*I*^*S*^, *F*^*S*^(0)).

Eq. (30) shows that in this limit, the *P* population’s mean rate is completely determined by the mean current onto the *E* cells and the *P* → *E* mean connection strength. The *P* → *P* and *E* → *P* connections only affect the *E* population’s mean firing rate.

### 2.2 Autocorrelation functions

We now consider the temporal autocorrelation functions. Since we assume that the *S* population is at a fixed-point, 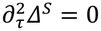, this equation reduces to

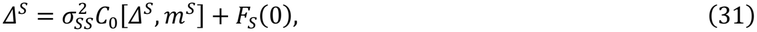

where 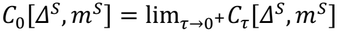Meanwhile using Eq. (29) gives 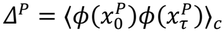 and thus

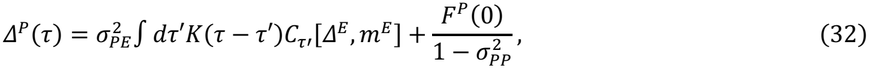

where *K*(*τ* − *τ*′) is the Green’s function of the operator 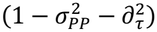:

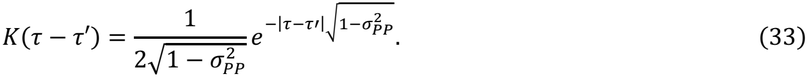

We can see that had we not assumed *σ*_*PP*_ < 1, the variance of the *P* population would diverge. Moreover, we can see from this solution that Δ^*P*^(0) = *O*(1) while *m*^*P*^ = *O*(*K*). Thus in the tightly coupled limit 1 ≪ *K* ≪ *N*^*μ*^, we can see that the ansatz Eq. (29) holds.

From the above equations it follows that the *E* temporal autocorrelation function is given by the equation

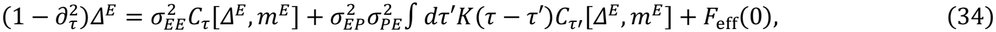

where we have defined the effective feedforward input variance *F*_eff_(*θ* − *θ*′), which is static in time:

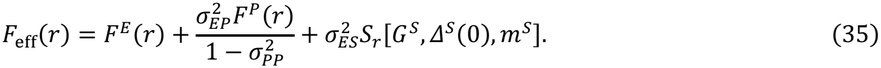

Physically, Eq. (34) shows the *P* cells provide a low-pass filtered feedback onto the *E* population.

Numerically, one first solves for the mean and temporal autocorrelation of the *S* population, which do not depend on the *E, P* means and autocorrelations. With *m*^*S*^, Δ^*S*^ in hand, the equations for *m*^*E*^, Δ^*E*^ can then be solved for, and *m*^*P*^, Δ^*P*^ follow.

### 2.3 Effective single-site picture: fixed points

We begin by considering the fixed-point regime 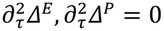. We will show that in this setting, the critical behavior of the system can be mapped onto the equations for the single site model with an effective inhibitory mean and variance.

In this setting and to leading order in 1/*K*, the *E* population mean-field equations reduce to

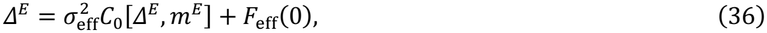

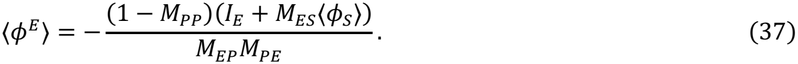

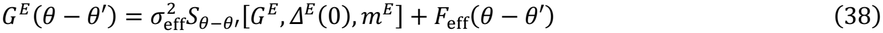

These are precisely the equations for a single inhibitory population with effective input and recurrent parameters:

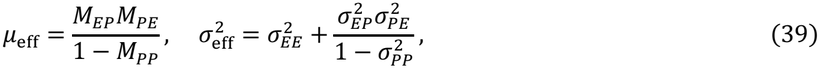

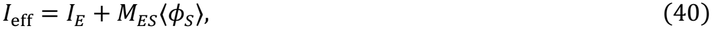

and *F*_eff_ as in Eq. (35). Note that in this effective single-site picture, the mean connection *µ*_eff_ is *negative*. This is because the disynaptic path *E* → *P* → *E* is stronger than the direct *E* → *E* path.

From the above reduction it follows that near the critical line, the spatial correlations for the *E* and *P* populations exhibit the same sharpening as a single inhibitory population to leading order in 1/*K*. The critical behavior of the system is controlled by the two parameters 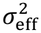 and 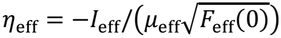.

### 2.4 Spatial tuning across inhibition states

We now ask whether the spatial tuning of an *E* cell in the high inhibition state is inherited from its tuning in the low inhibition state. The idea is to repeat the two-copy construction that we used for the spatial correlation function, but to let the two copies differ in their mean drive rather than in their position.

Consider two independently initialized copies of the same network, with the same draws of 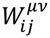 and 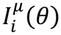. Both copies sit at the same position *θ*, so every cell receives exactly the same spatial input in the two copies. The only difference between them is the constant input to the *S* cells: copy *a* receives the low inhibition drive 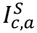, and copy *b* receives the high inhibition drive 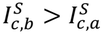. We denote the means and autocorrelation functions of the two states by 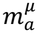, 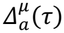 and 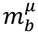, 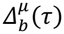. These are obtained by solving the mean-field equations separately for each state, as described above. Two numbers derived from the autocorrelation function will matter below. The first is its long-time limit, 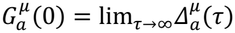, which is the variance across cells of the time-averaged current. The second is the remainder, 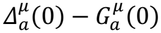, which is the variance of the fluctuations of a cell’s current in time around its own average. In a fixed-point state there are no fluctuations in time and the remainder is zero.

Ultimately we want to understand how the spatial tuning of the *S* cells affects out-of-field firing in the *E* population. The new order parameter that this requires is the *cross-state correlation function*,

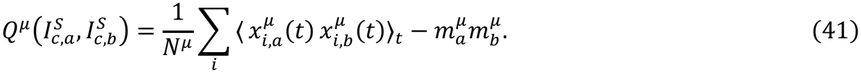

The equation for *Q*^*μ*^ follows from the same argument as Eq. (14). The result is the self-consistent equation:

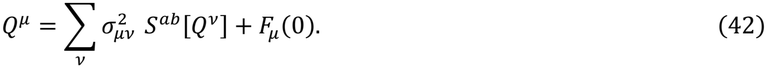

Here *S*^*ab*^[*Q*^*ν*^] = ⟨*ϕ*(*x*)*ϕ*(*x*′)⟩_*c*_ is the functional of Eq. (16) with unequal marginals: *x* has mean 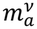 and variance 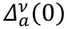, *x*′ has mean 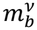 and variance 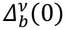, and their covariance is *Q*^*ν*^. The effective single-site reduction applies as before. The equation for *Q*^*S*^ closes on itself, and the ansatz Eq. (29) eliminates *Q*^*P*^, which leaves a single equation for the *E* population:

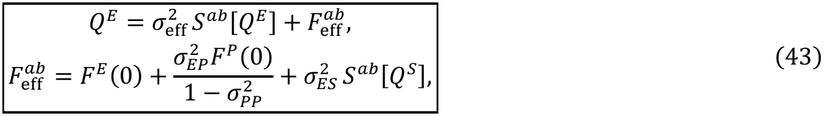

with 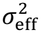 as defined above. This equation does not assume that either state is at a fixed point.

#### 2.4.1 Out-of-field firing in the high inhibition state

When the *S* cells are driven and the network settles into the high inhibition state, how much of the firing of the *E* population comes from cells that were not in a place field at that position beforehand? If the high inhibition state were simply a thresholded copy of the low inhibition state, the answer would be almost none.

We first need to say what it means for a cell to be in a place field. The low inhibition state is chaotic, so we characterize a cell’s spatial tuning by its time-averaged rate ⟨*ϕ*(*x*_*a*_(*t*))⟩_*t*_, holding the spatial inputs fixed. We call a cell *in-field* at the current position if this time-averaged rate is at least one standard deviation above the average rate of the *E* population in that state, ⟨*ϕ*^*E*^⟩_*a*_ + *s*_*a*_, and *out-of-field* otherwise. Here *s*_*a*_ is the standard deviation of the time-averaged rate across the *E* population. The quantity we are after is the fraction of the net *E* firing rate in the high inhibition state that is attributable to out-of-field cells.

To compute this fraction we need the contribution to the mean rate in the high inhibition state from the cells that are out-of-field in the low inhibition state. This is an average in one state conditioned on an event in the other, so it requires the joint distribution of a cell’s activity across the two states. In the mean-field limit, that joint distribution is a Gaussian process *P*[*x*_*a*_, *x*_*b*_] over pairs of trajectories, with means 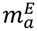 and 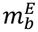, autocovariances 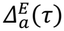 and 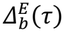, and a cross-covariance equal to *Q*^*E*^ at every time lag. Since the out-of-field condition constrains the whole trajectory *x*_*a*_(*t*) through its time average, the average we need is a path integral:

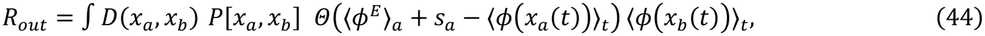

where the Heaviside step function *Θ* enforces the out-of-field condition and the last factor is the rate of the same cell in the high inhibition state.

At a fixed location, the current *x*_*a*_(*t*) of a cell fluctuates around its time average *u*_*a*_ with a Gaussian variance 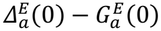 that is the same for every cell. The time average in the step function can therefore be written as the Gaussian integral

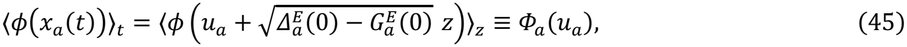

with *z* ∼ *N*(0,1), and *u*_*a*_, *u*_*b*_ the time-averaged trajectories. Since *Φ*_*a*_ is increasing, a cell is out-of-field exactly when *u*_*a*_ < *u*^∗^, where *Φ*_*a*_(*u*^∗^) = ⟨*ϕ*^*E*^⟩_*a*_ + *s*_*a*_. We assume that the high inhibition state is at a fixed point, so that *x*_*b*_(*t*) = *u*_*b*_ and the rate of the cell is *ϕ*(*u*_*b*_). The trajectories then enter Eq. (44) only through *u*_*a*_ and *u*_*b*_, which are jointly Gaussian across cells with means 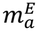 and 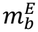, variances 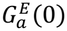 and 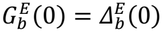, and covariance *Q*^*E*^. In particular, 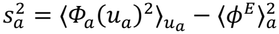. Writing *p*(*u*_*a*_, *u*_*b*_) for this bivariate Gaussian density,

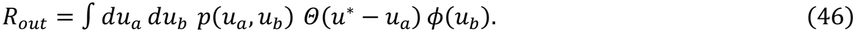

Finally, we divide by the same integral without the step function, which is the average rate of the whole *E* population in the high inhibition state, ⟨*ϕ*^*E*^⟩_*b*_. This gives the fraction of the net *E* firing rate in the high inhibition state that is attributable to out-of-field cells:

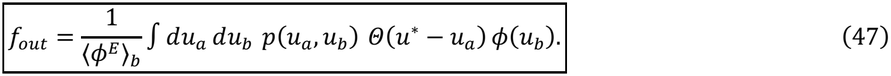

This is the quantity plotted in Extended Data Fig. 2d.

The fraction is controlled by the normalized correlation 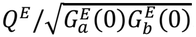. It is smallest when the two states are perfectly correlated, and it rises as *Q*^*E*^ → 0 ^+^. Spatial input to the *S* cells lowers this correlation through the last term of 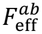, because the two drives silence different sets of *S* cells and thus produce out-of-field firing.

## 3 Parameter values for simulations

Here we give the parameter values used for the simulations of Fig. 2.

## Footnotes

1 Note that this function measures the correlations between *instantaneous* activity patterns between the two copies.

